# Biochemical constraints limit photosynthesis in cowpea under a heatwave

**DOI:** 10.64898/2026.12.04.771414

**Authors:** R. E. Biney, I. Robertson, E. Carmo-Silva, S. H. Taylor

## Abstract

Cowpea (*Vigna unguiculata* (L.) Walp.) is a major source of protein in Sub-Saharan Africa and its crop yield is expected to decline due to exacerbated heatwaves threatening future production. To date, studies on heat resilience in cowpea have focused on reproductive resilience. However, understanding the factors limiting photosynthesis during heatwaves is essential to breed climate resilient highly productive varieties. This study evaluated cowpea leaf physiology (*A_net_*, *g_sw_*, Φ*_PSII_*), including biochemical capacity (*V_cmax,25°C_*, *J_max,25°C_*, *TPU_25°C_*), and biomass accumulation under a simulated five-day heatwave of 38/28°C (day/night), 10°C above control temperature, during the vegetative-growth stage. Two heat-tolerant (CB27, Yacine) and two heat-sensitive (IT82E-18, IT86D-1010) genotypes were evaluated. The heatwave impacted net photosynthesis (*A_net_*) by increasing stomatal conductance (*g_sw_*) and Photosystem II efficiency (Φ*_PSII_*) while decreasing temperature normalised maximum Rubisco carboxylation (*V_cmax,25°C_*) and chlorophyll content for most genotypes; however, CB27 showed a marginal improvement in *A_net_* under heat, linked with no significant decline in *V_cmax,25°C_*. The among genotype pattern of resilience to heat in photosynthetic performance did not strictly align with their vegetative-stage biomass accumulation but was aligned with expectations of yield resilience in response to heat. These insights into genetic variation in cowpea leaf physiological resilience to heat have potential to inform breeding strategies and suggest a link between maintenance of Rubisco activity and improved heat tolerance in cowpea.

## Introduction

A 3-4 ^∘^C temperature increase is expected to cause a 25 -35% decrease in crop yield in Africa (Chadalavada et al., 2021). Cowpea (*Vigna unguiculata* (L.) Walp.) is a warm-adapted legume cultivated in tropical regions, especially Sub-Saharan Africa. It is an important crop for consumers, livestock, and producers due to its high nutritional value, ability to survive under harsh conditions, and its ability to fix soil nitrogen (Boukar et al., 2013; Cardona et al., 2020). Although cowpea copes well with unfavourable conditions like drought and heat, its resilience is threatened by increasing occurrence of high temperature severity, frequency, and duration associated with climate change (Bita and Gerats, 2013; Hatfield and Prueger, 2015; Drake et al., 2018; Dave et al., 2024).

Establishing the impact of heatwaves on crop production is complex. For example, the definition of a heatwave is contested. Frich et al. (2002) describes it as a period of 5 consecutive days with a maximum temperature that is 5 ^∘^C above the normal temperature within a calendar year. By contrast, De Boeck et al. (2010) argue that using absolute thresholds such as 5 ^∘^C does not account for climatic variabilities across different regions. They argue instead that using the 90th percentile of the maximum daily temperature (T_max_) is a better index. Despite this, several studies have focused on understanding the impact of prolonged and continuously elevated temperatures on legumes (Singh and Collins, 2024; Jha et al., 2025). Heat impacts legumes at all growth stages, and impacts at the reproductive stage have been shown to contribute to yield loss (Soba et al., 2022). Elevated temperatures contribute to photosynthetic inefficiencies (Bita and Gerats, 2013; Zahra et al., 2023; Gjindali et al., 2025) as well as causing detrimental effects during the reproductive phase causing pollen reduction, increased pollen abnormalities, and sterility, all contributing to yield reduction (Dave et al., 2024; Sher et al., 2024; Siebers et al., 2015; Thomey et al., 2019; Soba et al., 2022). Heatwaves have also been shown to have a greater detrimental effect on the physiology of crops than constant or gradually elevated temperatures (Ameye et al., 2012). Kumar et al. (2025) have shown that short-term heat stress imposed between 16 and 45 days after sowing of cowpea caused the most significant decrease in morphological and physiological traits compared with other growth stages. Yet, limited information exists on the impact of short temperature extremes like heatwaves on leaf physiology of legumes during the early developmental stages.

Establishing the physiological factors that limit photosynthesis in cowpea under heatwave conditions is necessary to provide key information needed to design strategies for improving the climate resilience of cowpea.

The response of plants to heat is dependent on the species, growth stage, and the duration and intensity of the heat. Effects on photosynthesis arise through impacts of heat on stomatal conductance or biochemical capacity for carbon dioxide (CO_2_) fixation, and both processes frequently contribute to the overall decrease in net assimilation under heat. A decline in stomatal capacity may result from stomatal closure due to increased vapour pressure deficit (VPD), which could be due to higher air temperature raising VPD or through a combination of higher temperature and lower humidity that may be associated with heatwave conditions. Stomatal closure may further induce declines in intercellular CO_2_ and contribute to increased photorespiration, increasing the metabolic cost of net CO_2_ assimilation. The imbalance between the utilisation of intercellular CO_2_ and excess light absorption can potentially lead to photoinhibiton and damage to the photosynthetic apparatus. (Siebers et al., 2015; Soba et al., 2022). Heat also decreases biochemical capacity, with a key mechanism being thermal sensitivity of the enzyme Rubisco activase that maintains Rubisco carboxylation activity (Salvucci and Crafts-Brandner, 2004; Siebers et al., 2015). While Rubisco remains stable at high temperatures up to 50 ^∘^C, activase, which removes inhibitory metabolites to maintain Rubisco in its active configuration, loses its catalytic capacity as temperature increases (Sage et al., 2008; Scafaro et al., 2023). The temperature sensitivity of Rubisco activase varies among isoforms within a species, for example, cowpea has four Rubisco activase isoforms, with the temperature at which catalytic activity declines ranging from 33 to 42 ^∘^C (Gjindali et al., 2025). Additionally, excessive heat causes a reduction in the capacity of light harvesting and electron transport needed to support regeneration of RuBP for the carboxylation reaction (Thomey et al., 2019; Sage et al., 2008). Reduction in RuBP regeneration at elevated temperatures has been proposed to be associated with the promotion of cyclic electron flow over linear electron flow, where the former contributes to maintaining ATP synthesis and the thylakoid pH gradient but diverts electron carriers required to support linear electron transport needed for RuBP regeneration (Sage et al., 2008). Scafaro et al. (2023) demonstrated that the biochemical capacity for carboxylation and RuBP regeneration jointly limit photosynthesis at elevated temperatures; the impact of high temperature on one factor can cause a feedback effect on the other, reducing the efficiency of photosynthesis.

To the best of our knowledge, no study has explored the mechanisms underlying decreased photosynthetic efficiency in cowpea during heat waves. Our main objectives were to (1) determine the impact of a heatwave on the photosynthetic efficiency of cowpea, particularly among genotypes with varying heat sensitivity, (2) identify the factors contributing to photosynthetic decline during heat stress, and (3) assess whether decreases in photosynthetic efficiency align with decreases in biomass under a heatwave. Four cowpea genotypes with varying heat tolerance were exposed to a controlled five-day heatwave of 10 ^∘^C above the control temperature, and both stomatal and biochemical constraints on photosynthetic performance were evaluated.

## Materials and Methods

### Plant materials and growth conditions

Four cowpea genotypes with varying degrees of reproductive heat sensitivity were used (Table 1). CB27 and Yacine were identified as the most heat-resilient, IT82E-18 as medium heat-sensitive, and IT86D-1010 as the most heat-sensitive genotype. Cowpea seeds for all genotypes were planted in 3-litre pots filled with a uniform mixture of 1:1 silver sand (Melcourt Garden and Landscape) and nutrient-rich compost (Petersfield Growing Mediums).

**Table 1.** Summary of cowpea genotypes with reported heat sensitivity and growth conditions.

| Genotype | Heat Sensitivity Classification | Temperature Range Used (Day/Night) | Growth Condition | Origin | Reference |
|---|---|---|---|---|---|
| Yacine | Low sensitivity | 35-43 °C / 25-30 °C | Field | Senegal, Africa | (Angira, 2016; Cissé et al., 2005) |
| CB27 | Low sensitivity | 35-43 °C / 25-30 °C | Field, Greenhouse | California, USA | (Angira, 2016; Lucas et al., 2013; Ehlers et al., 2000; Huynh et al., 2018) |
| IT82E-18 | Medium sensitivity | 43 / 28 °C | Field, Greenhouse | Nigeria, Africa | (Lucas et al., 2013; Huynh et al., 2018) |
| IT86D-1010 | High sensitivity | 38-43 °C / 25-30 °C | Field | Nigeria, Africa | (Angira, 2016) |

At sowing, the pots were watered to the medium’s water-holding capacity. The plants were grown in four growth cabinets (MC1000, Snijders Labs) equipped for CO_2_ addition. Each cabinet contained one plant of each genotype, with the genotypes randomly arranged within each cabinet (Figure S1). The experiment was conducted in four successive rounds, with two cabinets per treatment in each round, and one replicate of each genotype, resulting in measurements for 64 plants in total (four biological replicates in total for each genotype/treatment combination), evenly split across the two treatments (control and heatwave) and four genotypes. Growth conditions were maintained at 28/18 ^∘^C (day/night), with a 12 h photoperiod (6:00-18:00) and a photosynthetic photon flux density (PPFD) of 700 µmol m^−2^ s^−1^ at canopy level, that were paired with constant 70% relative humidity and 400 ppm CO_2_ concentration. These are common conditions used for cowpea growth experiments in controlled environment conditions. In half of the cabinets, 17 days after sowing (DAS), when the plants had reached the V4 phenological stage (third open trifoliate leaf) according to the scale of Oliveira et al. (2018), conditions were adjusted to an intermediate heatwave temperature of 34/24 ^∘^C for one day. This was followed by a five-day continuous heatwave at 38/28 ^∘^C and then returned to control conditions for three days (Figure 1). While the V4 phenological stage was selected to ensure that measurements were collected on physiologically mature plants, the selected heatwave regime also represented temperatures above those experienced in cowpea-growing regions at the time of the experiment.

**Figure 1.**
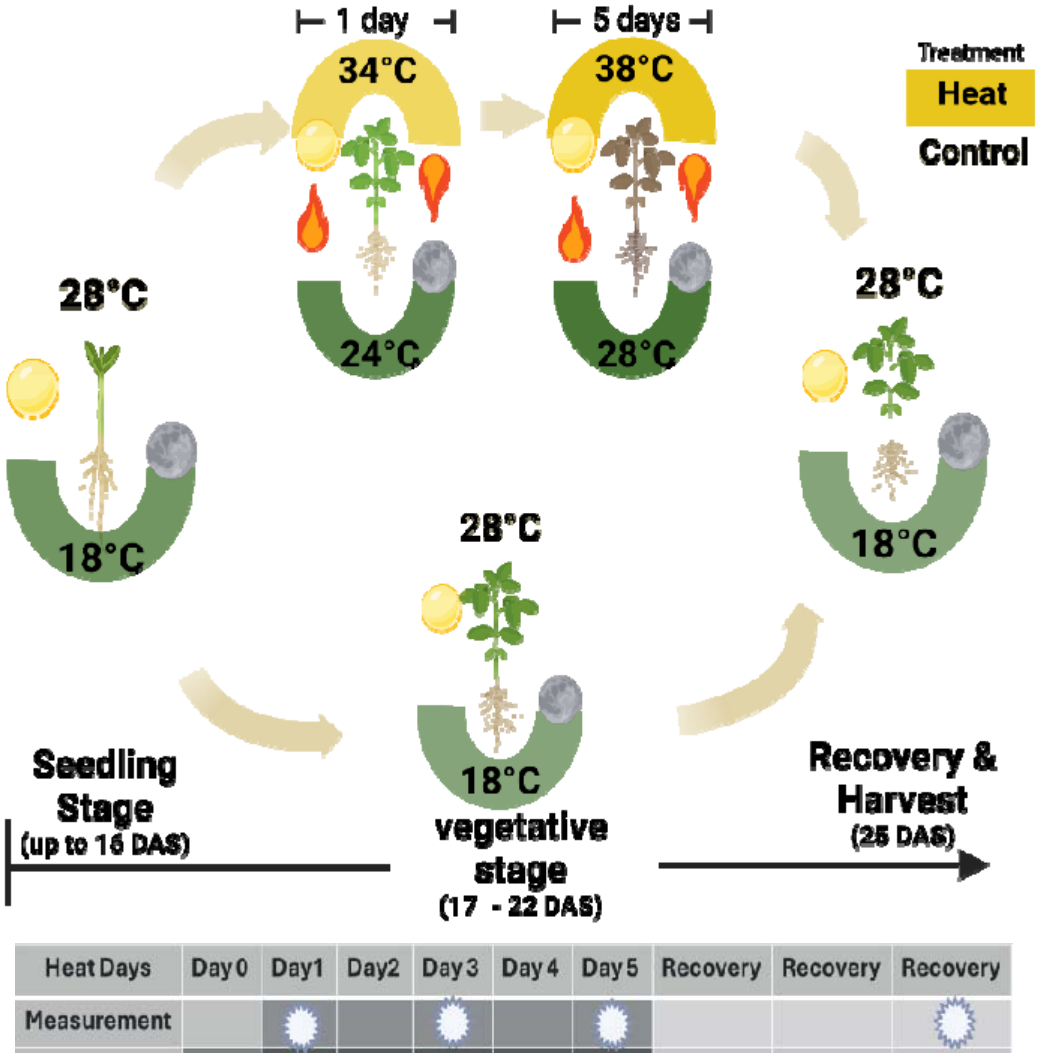
Experimental scheme of the control and heatwave cowpea plant treatments. Control plants were grown throughout at 28/18 ^∘^C (day/night). Heatwave plants were grown under control conditions until 17 days after sowing (DAS), then exposed to an intermediate transition day into the heatwave (34/24 ^∘^C, Day 0), followed by five days of heatwave (38/28 ^∘^C, days 1 -5) and a three-day recovery (28/18 ^∘^C). Gas exchange measurements were taken on heat days 1, 3, 5, and the 3rd recovery day. Leaf samples for biochemistry and plant biomass were taken 26 days after sowing (the 4th recovery day).

Temperatures of 33-26 ^∘^C during the day and 20-24 ^∘^C at night have been reported for cowpea-growing regions (Barros et al., 2021; Mohammed et al., 2024) therefore, the five-day heatwave temperature of 38/28 °C represented an increase of approximately 2-5 °C during the day and 4-8 °C at night relative to these reported ranges. Apart from temperature, all other growth conditions were kept the same. The leaf-to-air VPD ranged between 1-1.5 kPa and 2-2.5 kPa for plants in the control and heatwave cabinets, respectively, due to the constant humidity maintained in all cabinets. Soil moisture content was maintained by watering to capacity on 10, 13, and 17 DAS, and subsequently every other day to avoid surface drying. A complete nutrient solution, prepared according to the manufacturer’s instructions (Miracle-Gro, Scotts), was applied once at 14 DAS, with 150 ml per plant to prevent nutrient limitation.

### Gas exchange measurements

Gas exchange measurements were conducted on the middle leaflet of the first fully expanded trifoliate leaf between 18-25 DAS, on the first, third, and fifth days of the 38/28 ^∘^C heatwave, and three days after the heatwave ended.

Each day, measurements began three hours (9:00) into the photoperiod and finished within five hours (17:00). An open gas exchange system with a 6 cm^2^ fluorescence chamber head (LI-6800F, LI-COR Inc.) was used. To maintain stable temperature and relative humidity conditions, both the cuvette and the LI-6800F console were kept inside the plant growth cabinet, which was only briefly opened to switch the gas exchange cuvette between leaves.

For each plant, spot measurements of photosynthesis (net CO_2_ assimilation rate (*A_net_*); stomatal conductance to water (*g_sw_*); intrinsic Water Use Efficiency (*WUE_i_*, calculated as the ratio of *A_net_* to *g_sw_*); intercellular [CO_2_] (*C_i_*); and chlorophyll fluorescence (efficiency of photosystem II, Φ*_PSII_*) were first conducted to capture operating performance. An airflow rate of 700 µmol s^−1^ was used, and cuvette conditions were set using PPFD 650 µmol m^−2^ s^−1^ and a [CO_2_] of 420 µmol mol^−1^ (corresponding to the current atmospheric level). Depending on the treatment (control/heat) the air temperature and relative humidity were adjusted to those of the respective growth chambers. After measuring operating performance, a saturating light of 1800 µmol m^−2^ s^−1^ was applied and net CO_2_ assimilation -intercellular [CO_2_] (*A*/*C_i_*) responses were measured using a series of [CO_2_]s (40, 120, 200, 250, 325, 420, 450, 500, 550, 750, 1000, 1250, 1500 and 1750 µmol mol^−1^). To achieve steady state in advance of the *A*/*C_i_* response measurements, 15-20 minutes was allowed at the saturating light intensity before starting measurements. For each [CO_2_], logs were made automatically when the chamber conditions were stable in a 60-240 s window after the change in [CO_2_]. Two LI-6800F were used so that two plants could be measured concurrently, and the genotype order was randomized on each measurement day. Mesophyll conductance to CO_2_ (*g_m_*) was not independently determined. Robust and validated measurement of *g_m_* require additional measurements beyond conventional gas exchange, such as chlorophyll fluorescence or isotopic discrimination and these must be combined with accurate parametrisation of Rubisco kinetics and their temperature responses. Direct estimation from *A*/*C_i_* curves can introduce uncertainty when *g_m_* and biochemical parameters are fitted simultaneously (Cousins et al., 2020; Flexas et al., 2008; Pons et al., 2009). Consequently, *A*/*C_i_* response curves, measured here without chlorophyll fluorescence, were used to identify *V_cmax_* as an estimate of apparent biochemical photosynthetic capacity that incorporates the influence of mesophyll CO_2_ diffusion.

The Farquhar-von-Caemmerer-Berry model was fitted to *A*/*Ci* responses using the *fit_c3_aci* function in the R package *PhotoGEA* (V1.1.0) (Lochocki et al., 2025) with R 4.4.2 (RCore-Team, 2024) and RStudio 2023.12 (Posit-Team, 2023). The [CO_2_] in the chloroplast was assumed to be equivalent to *C_i_* by using an infinite mesophyll conductance (Lochocki et al., 2025). Parameters obtained from the models were apparent values for maximum rate of Rubisco carboxylation (*V_cmax_*), maximum rate of RuBP regeneration (*J_max_*) and triose phosphate utilization (*TPU*). Rates were adjusted to 25 ^∘^C using temperature corrections for tobacco (Sharkey et al., 2007) implemented in *PhotoGEA*.

### Chlorophyll content

The chlorophyll content in leaves of cowpea plants under control and heat conditions was assessed using two methods. On days when gas exchange measurements were recorded, the relative chlorophyll content was measured non-destructively in the same middle leaflet of the first trifoliate leaf using the MC-100 Chlorophyll Concentration Meter (Apogee Instruments). In addition, one day after the final gas exchange measurements, at 26 DAS, four leaf discs (2.2 cm^2^ total leaf area) were collected from the same leaflets used for the gas exchange measurements. These leaf discs were rapidly frozen in liquid nitrogen then stored at −80 ^∘^C until chlorophyll content analysis. Leaf extracts were prepared according to Sales et al. (2020) with some modifications. The extract was prepared using 650 µL extraction buffer containing 50 mM Tricine-NaOH, pH 8.0, 10 mM EDTA, 1% PVP_40_ , 5 mM DTT, 1 mM PMSF, and 10 µM Leupeptin. A cold mortar and pestle were used in grinding the leaf into a homogenate. A 20 µl aliquot of leaf homogenate was collected into a tube containing 480 µl ethanol, mixed, and stored in the dark for over an hour to extract the chlorophyll from the homogenate as described by Sales et al. (2022). This was followed by a three-minute centrifugation at room temperature and 18,800 × *g* to pellet leaf debris. Absorbance at 470, 664, and 649 nm was measured immediately from 300 µl of the supernatant using a Microplate Reader (CLARIOStar and MARS Data Analysis, BMG Labtech). The quantity of total carotenoids, chlorophyll*_a_*, chlorophyll*_b_* and total chlorophyll_(*a*+*b*)_ were calculated according to the method described by Lichtenthaler (1987).

### Plant Biomass

The above and belowground biomass of all plants were harvested at 26 DAS (Figure S2). The biomass was separated into leaves, stems, and roots. The plant roots were gently washed with water to separate the compost from the roots. Biomass was dried in an oven at 45 ^∘^C for five days, after which dry weights were determined using an analytical balance.

### Statistical analysis

Gas exchange measurements were taken from all 64 plants at four time points throughout the heat experiment, resulting in a total of 256 instantaneous measurements and *A*/*C_i_* curves. For the *A*/*C_i_* curves, 11 measurements were removed from the analysis due to inconsistent data points. Another set of 3 and 23 measurements for *J_max_* and *TPU*, respectively, were excluded due to insufficient points relevant to fitting the respective models (Table S1).

Differences in *A_net_* , *g_sw_* , *V_cmax_*, *J_max_*, and *TPU* were identified using the *lmer* function from the *lme4* package in R (Bates et al., 2015), fitting a Linear Mixed Model (LMM) that accounted for the repeated measurements in the study. Treatment, day of heatwave exposure, and genotype were included as fixed effects, while plant was included as a random effect. For biomass and chlorophyll data, which were determined only at the end of the experiment, a two-way analysis of variance (ANOVA) was employed. A critical probability level of *α* = 0.05 was used to determine the significance of the observed differences for all analyses. Estimated Marginal Means (*emmeans*) and Tukey’s HSD were used to resolve differences in pairwise comparisons within the LMM and ANOVA, respectively. Plots were prepared using the R packages *ggplot2* (Wickham, 2023) and *patchwork* (Pedersen, 2025).

## Results

Among genotype differences and the impact of heat on cowpea leaf gas exchange The genotypes previously characterised as tolerant and sensitive to heat showed opposing *A_net_* responses to the heatwave. At the control temperature, the heat sensitive genotypes IT82E-18 and IT86D-1010 exhibited significantly higher average *A_net_* (24 -26 µmol m^−2^ s^−1^) compared with the tolerant genotypes CB27 and Yacine (20 -21 µmol m^−2^ s^−1^). The heatwave eliminated this difference, resulting in a slight increase in *A_net_* for CB27 (8.5%) and Yacine (5.8%), a small decrease in *A_net_* for IT86D-1010 (6.9%) and a significant 12.4% decrease in *A_net_* for IT82E-18 (Figure 2A). During the recovery period, a further reduction in *A_net_* was observed in IT82E-18 while the other genotypes showed stable *A_net_* relative to their respective control plants.

**Figure 2.**
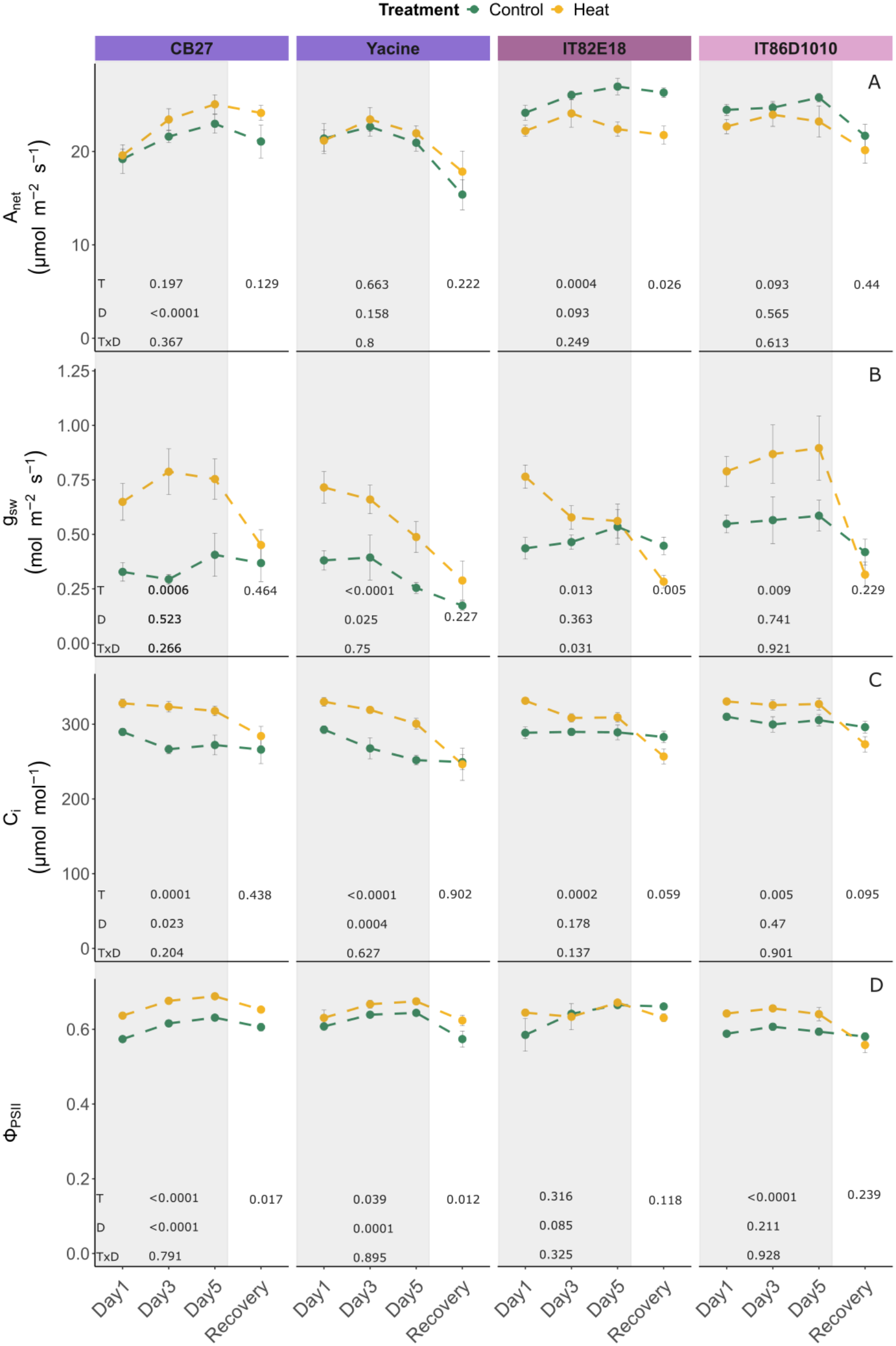
Gas Exchange measurements of (A) net CO_2_ assimilation (*A_net_*, µmol m^−2^ s^−1^), (B) stomatal conductance to water (*g_sw_* , mol m^−2^ s^−1^), (C) intercellular CO_2_ concentration (*C*_i_, µmol mol^−1^), and (D) quantum efficiency of PSII (*Φ_PSII_*) of heat tolerant (Yacine, CB27) and heat sensitive (IT82E-18, IT86D-1010) cowpea genotypes at control (28 / 18 ^∘^C, green) and heatwave (38 / 28 ^∘^C, yellow) temperatures on days 1, 3 and 5 of a five-day heatwave, and 3rd day of recovery measured at treatment temperature conditions (control or heatwave). Shown are mean values ± SE (N = 8). Background colours of genotype strip labels: lavender, mauve and pink, respectively correspond to low, medium and high sensitivity to heat. Asterisks indicate significance at: *, *P* < 0.05; **, *P* < 0.001; ***, *P* < 0.0001, of P-values for treatment (T) during the heatwave (days 1-5), P-values for day (D) and the interaction (T × D) are also shown. ANOVA details: Table S2 and S3.

There were significant increases in *g_sw_* during the heatwave for three of the genotypes. At the control temperature, *g_sw_* was consistent for all genotypes, averaging between 0.3 -0.5 mol m^−2^ s^−1^. The heatwave significantly increased *g_sw_* for all genotypes; however, *g_sw_* of IT82E-18 increased only on the first day of the heatwave, then declined and remained stable at values closer to the controls on heatwave days 3 and 5 (Figure 2B). During the recovery, CB27 and Yacine showed decreases in *g_sw_* to rates slightly above and consistent with those of their respective controls. IT82E-18 and IT86D-1010 showed decreases in *g_sw_* to levels lower than their respective controls, significantly so in the case of IT82E-18 (Figure 2B). During the heatwave, *C_i_* was significantly greater for all genotypes (299 -314 µmol mol^−1^; Figure 2C) representing the balance between significant decreases in *A_net_* (IT82E-18) and significant increases in *g_sw_* (CB27, Yacine and IT86D-1010) and suggesting a general decrease in *A_net_* relative to leaf conductance. For the two sensitive genotypes (IT82E-18 and IT86D-1010), during recovery *C_i_* was marginally lower for plants that had been exposed to heat (Figure 2C). Consistent with the overall pattern in *C_i_*, the heatwave significantly reduced the *WUE_i_* for all genotypes (Figure S3). The tolerant genotypes (CB27 and Yacine) sustained higher *WUE_i_* than IT82E-18 and IT86D-1010 under the control temperature, but a significant interaction term for treatment × genotype was associated with *WUE_i_* advantages to the tolerant genotypes being eliminated by heat (Figure S3). During the recovery stage, *WUE_i_* in heatwave treated plants either returned to a similar level (CB27 and Yacine) as the control or improved (IT82E-18 and IT86D-1010) relative to the control plants (Figure S3).

As for *C_i_*, patterns of differences in Φ*_PSII_* aligned with integrated changes in *A_net_* relative to *g_sw_* . For all genotypes except IT82E-18, the heatwave was linked with a significant increase in Φ*_PSII_* (Figure 2D). Therefore, the three genotypes (CB27, Yacine and IT86D-1010) that showed consistently higher *g_sw_* during the heat treatment showed concurrent increases in Φ*_PSII_* (Figure 2D). Additionally, during the recovery period, Φ*_PSII_* of the relatively heat tolerant CB27 and Yacine remained significantly higher in heat treated plants compared with controls (Treatment, *p* ≤ 0.017; Figure 2D). During recovery, the more sensitive IT82E-18 and IT86D-1010 showed lower Φ*_PSII_* in heat treated than control plants (although that difference was not significant: Treatment, *p* ≥ 0.118; Figure 2D).

Summarizing, leaf physiology aligned with categorisation of the genotypes based on heat tolerance, with better photosynthetic performance in heat tolerant genotypes compared with heat sensitive genotypes. Furthermore, the combination of higher *g_sw_* and *C_i_* suggested that even where *A_net_* and/or Φ*_PSII_* were increased or maintained, heat forced reductions in relative efficiency of *A_net_* compared with *g_sw_* .

### CO_2_ response curve analysis

The 25 ^∘^C normalized parameters (*V_cmax_*_,25∘C_, *J_max_*_,25∘C_, and *TPU*_25∘C_), indicating biochemical capacity, were different between the genotypes, both under control conditions, and in terms of their responses to heat (Figure 3, Table 2). At the control temperature, IT82E-18 exhibited the highest *V_cmax_*_,25∘C_ between days 1 and 5, with an average of 163 µmol m^−2^ s^−1^. By comparison, the other genotypes exhibited average rates of 141 (Yacine), 139 (CB27), and 138 (IT86D-1010) µmol m^−2^ s^−1^ at the same temperature regime over the same period. The heatwave significantly decreased *V_cmax_*_,25∘C_ in IT82E-18 (−24%), IT86D-1010 (−19%) and Yacine (−11%), but did not significantly decrease *V_cmax_*_,25∘C_ of CB27 (Figure 3A), however, a significant treatment × genotype effect was observed during the recovery period (Table 3). Heat induced decreases in *V_cmax_*_,25∘C_ persisted during recovery in IT82E-18, but there was no evidence of significant differences compared with controls for heatwave treated Yacine, IT86D-1010, or for the heat resistant CB27 (Figure 3A).

**Figure 3.**
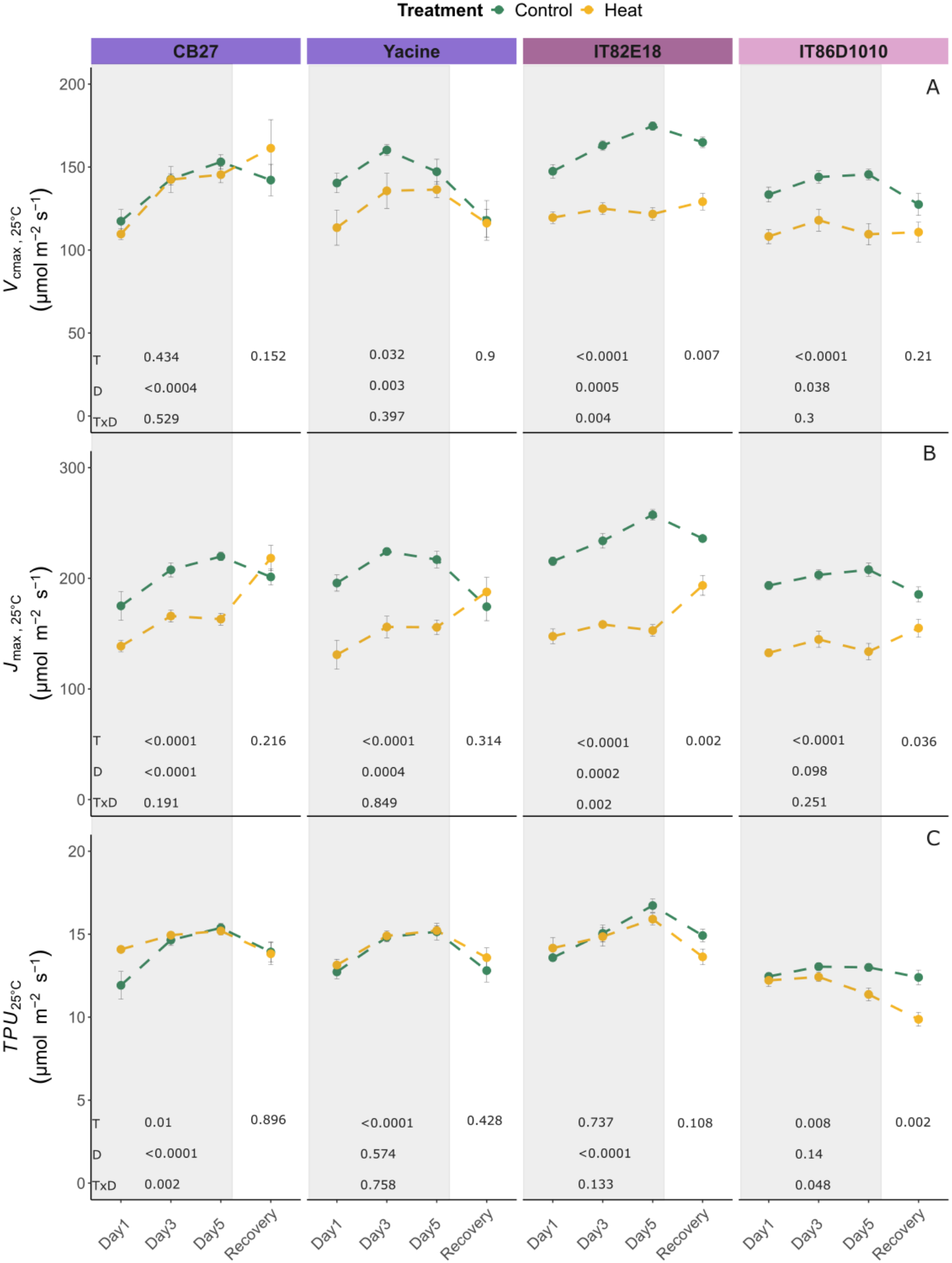
The response of rate-limiting components of photosynthesis to the heatwave, expressed as values normalised to 25 ^∘^C. (A) maximum rate of carboxylation (*V_cmax_*_,25_∘_C_, µmol m^−2^ s^−1^), (B) RuBP regeneration rate (*J_max_*_,25_∘_C_, µmol m^−2^ s^−1^) and (C) triose-phosphate utilisation rate (*TPU*_25_∘_C_, µmol m^−2^ s^−1^) of heat-tolerant (CB27, Yacine) and heat-sensitive (IT82E-18, IT86D-1010) cowpea genotypes at control (28 / 18 ^∘^C, green) and heatwave (38 / 28 ^∘^C, yellow) temperatures. Days 1, 3, and 5 correspond to the heatwave, and recovery was measured on the 3rd day after the heatwave ended. Values are means ± SE (N = 8 in all, except *J_max_*_,25_∘_C_ for IT82E-18 and IT86D-1010; N < 8, *TPU*_25_∘_C_ for CB27 and Yacine; *N* ≤ 5, and for IT82E-18 and IT86D-1010; *N* ≤ 6). The colours; lavender, mauve and pink correspond to genotypes with low, medium and high sensitivity to heat respectively. Asterisks indicate significant differences at: *, *p* < 0.01; **, *p* < 0.001; ***, *p* < 0.0001. P-values of Treatment (T), day (D), and their interaction (T × D) represent variations observed during the heatwave days (1-5) and recovery. ANOVA details: Table 2 and 3.

**Table 2.** Statistical summary of biochemical photosynthetic parameters normalized at 25 ℃ for the experimental factors: day, treatment, genotype, and their interactions during the heatwave (Days 1 -5). Asterisks indicate significance at: *, p < 0.01; **, p < 0.001; ***, p < 0.0001

| Variation source | *V*<sub>cmax</sub>(*μ*mol m<sup>-2</sup> s<sup>-1</sup>) | *J*<sub>max</sub>(*μ*mol m<sup>-2</sup> s<sup>-1</sup>) | TPU (*μ*mol m<sup>-2</sup> s<sup>-1</sup>) |
|---|---|---|---|
| Treatment | < 0.0001<sup>***</sup> | < 0.0001<sup>***</sup> | 0.988 |
| Day | 0.0001<sup>***</sup> | < 0.0001<sup>***</sup> | < 0.0001<sup>***</sup> |
| Genotype | 0.005<sup>**</sup> | 0.0001<sup>***</sup> | < 0.0001<sup>***</sup> |
| Treatment × Day | 0.468 | 0.007<sup>***</sup> | < 0.0001<sup>***</sup> |
| Treatment × Genotype | 0.001<sup>**</sup> | 0.004<sup>**</sup> | 0.059<sup>*</sup> |
| Day × Genotype | 0.0002<sup>***</sup> | 0.008<sup>**</sup> | < 0.0001<sup>***</sup> |
| Treatment × Day × Genotype | 0.050<sup>*</sup> | 0.225 | 0.363 |

**Table 3.** Statistical summary of biochemical parameters for the experimental factors: treatment, genotype, and their interaction on the recovery day. Asterisks indicate significance at: *, *p* < 0.01; **, *p* < 0.001; ***, *p* < 0.0001

| **Variation source** | *V*<sub>cmax</sub>(*μ*mol m<sup>-2</sup> s<sup>-1</sup>) | *J*<sub>max</sub>(*μ*mol m<sup>-2</sup> s<sup>-1</sup>) | *TPU* (*μ*mol m<sup>-2</sup> s<sup>-1</sup>) |
|---|---|---|---|
| Treatment | 0.187 | 0.171 | 0.023<sup>***</sup> |
| Genotype | 0.0003<sup>***</sup> | < 0.0001<sup>***</sup> | < 0.0001<sup>***</sup> |
| Treatment × Genotype | 0.030<sup>*</sup> | 0.004<sup>**</sup> | 0.045<sup>*</sup> |

From day one, the heatwave significantly reduced *J_max_*_,25°C_ for all the genotypes (Figure 3B, Table 2). While CB27 experienced a smaller reduction of −14%, the other genotypes exhibited about 26% average reduction relative to their controls. Significant differences in *J_max_*_,25°C_ was also observed among the genotypes during the recovery period (Table 3) with the heat-sensitive genotypes, IT82E-18 and IT86D-1010 recording lower rates (Figure 3B).

*TPU* was not consistently observed across measurement time points in all genotypes, particularly in Yacine (Figure 3C, N = 4-7). There was little difference in *TPU*_25∘C_ between the control and heatwave plants for Yacine, CB27, and IT82E-18 (Table 2), although the heatwave significantly increased the *TPU*_25∘C_ in CB27 on heat day 1 (Figure 3C). On the other hand, IT86D-1010, with a greater number of data points (N = 6-8), experienced a significant 10% reduction in *TPU* relative to its control on day 5 of the heatwave, a pattern that persisted during the recovery phase (Figure 3C).

### Chlorophyll content

Measurements of chlorophyll content index using a hand-held meter indicated that the heatwave caused significant decreases in chlorophyll content for all genotypes except CB27 (Figure 4); this pattern of decrease in chlorophyll content parallels the pattern observed for *V_cmax_*_,25∘C_. After the heatwave, chlorophyll content of IT86D-1010 recovered to show no significant difference between the treatments, but significant decreases observed in Yacine and IT82E-18 during the heatwave persisted.

**Figure 4.**
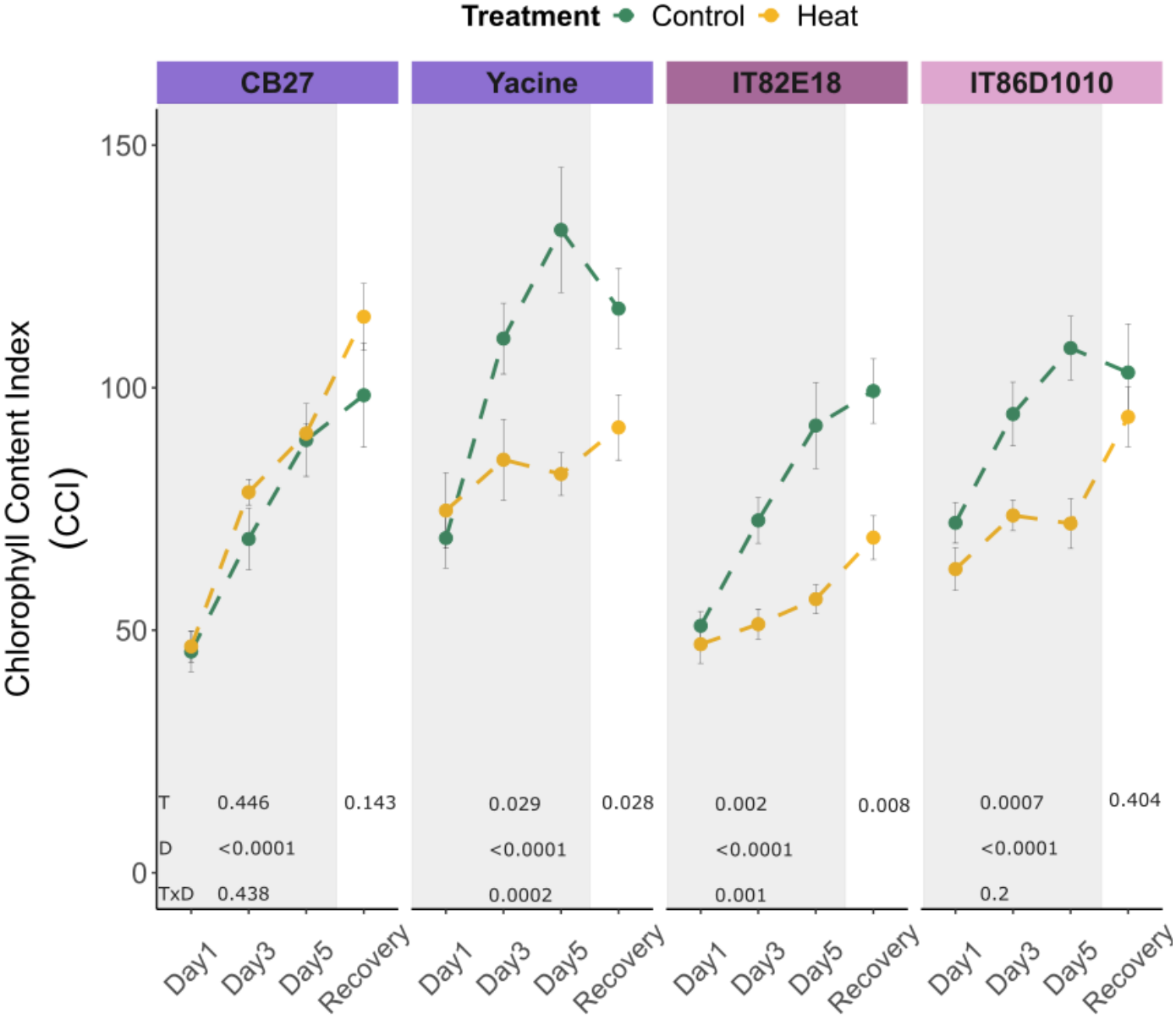
Leaf chlorophyll content of genotypes on the heatwave days (1, 3, and 5) and the third recovery day, measured with a chlorophyll meter, for heat-tolerant (Yacine, CB27) and heat-sensitive (IT82E-18, IT86D-1010) cowpea genotypes. Control (28 ^∘^C /18 ^∘^C, green), heatwaves (38 ^∘^C /28 ^∘^C, yellow). Mean ± SE (N = 8). The strip label colours lavender, mauve and pink correspond to genotypes with low, medium and high sensitivity to heat respectively. Asterisks indicate significant differences at: *, *P* < 0.01; **, *P* < 0.001; ***, *P* < 0.0001. Significance (*p*-values) of treatment (T), day (D), and their interaction (T × D) are shown during the heatwave, whereas only T was tested during recovery. For ANOVA details, see Table S4.

At the end of the recovery period, leaf extracts were used to determine photosynthetic pigment contents, and these showed no significant differences in pigment amounts between control and heat treated plants (Table 4); however, the contrast between a slight increase in mean chlorophyll*_a_*_+*b*_ for heat exposed CB27 and decreases in mean chlorophyll*_a_*_+*b*_ for the other three genotypes was consistent with measurements from the chlorophyll content index. Measurements of carotenoid content (which were not possible to determine using the hand-held meter) ranged between 221 and 248 mg m^−2^ in control plants. Differences between control and heat treated plants were relatively small for the more heat resistant CB27 (−8 mg m^−2^) and Yacine (+6 mg m^−2^), but larger, negative changes in carotenoid content were identified in the more heat sensitive IT82E-18 (−37 mg m^−2^) and IT86D-1010 (−38 mg m^−2^). The only significant difference between control and heat treated plants, in any of the leaf-pigment-extract-derived values, was for Chl*_a_*_/*b*_ of Yacine (a result that is only marginally significant and may be anomalous, being linked with a reduced Chl*_a_*_/*b*_ in the control treatment relative to Chl*_a_*_/*b*_ values seen in other genotypes (Table 4).

**Table 4.**
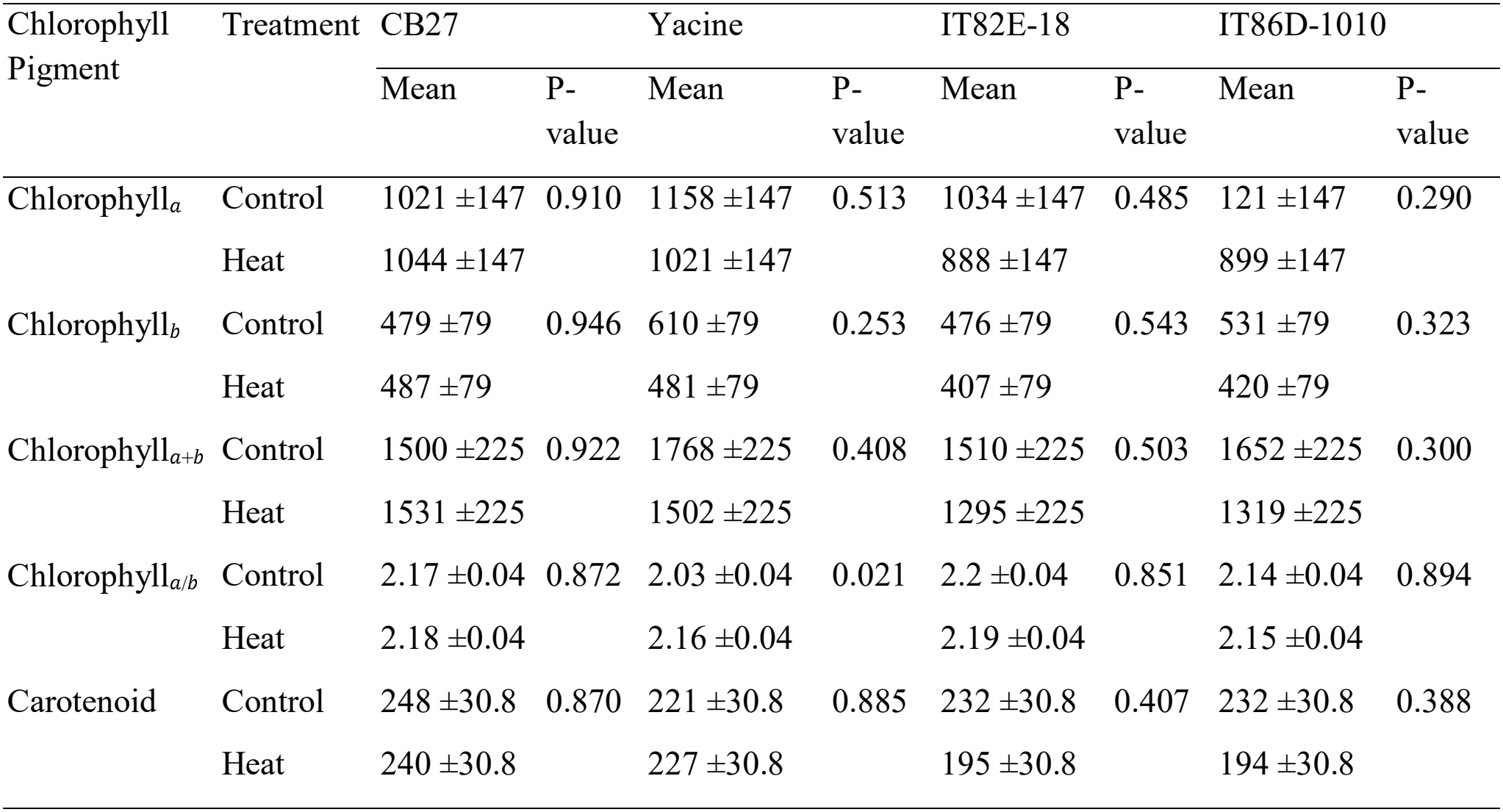
Chlorophyll and carotenoid concentrations (mg m^−2^) and associated p-values under control and heat conditions across four cowpea genotypes collected 26 DAS.

| Chlorophyll Pigment | Treatment | CB27 |  | Yacine |  | IT82E-18 |  | IT86D-1010 |  |
|  |  | Mean | P-value | Mean | P-value | Mean | P-value | Mean | P-value |
|---|---|---|---|---|---|---|---|---|---|
| Chlorophyll<sub>*a*</sub> | Control | 1021 ±147 | 0.910 | 1158 ±147 | 0.513 | 1034 ±147 | 0.485 | 121 ±147 | 0.290 |
|  | Heat | 1044 ±147 |  | 1021 ±147 |  | 888 ±147 |  | 899 ±147 |  |
| Chlorophyll<sub>*b*</sub> | Control | 479 ±79 | 0.946 | 610 ±79 | 0.253 | 476 ±79 | 0.543 | 531 ±79 | 0.323 |
|  | Heat | 487 ±79 |  | 481 ±79 |  | 407 ±79 |  | 420 ±79 |  |
| Chlorophyll<sub>*a*+*b*</sub> | Control | 1500 ±225 | 0.922 | 1768 ±225 | 0.408 | 1510 ±225 | 0.503 | 1652 ±225 | 0.300 |
|  | Heat | 1531 ±225 |  | 1502 ±225 |  | 1295 ±225 |  | 1319 ±225 |  |
| Chlorophyll<sub>*a*/*b*</sub> | Control | 2.17 ±0.04 | 0.872 | 2.03 ±0.04 | 0.021 | 2.2 ±0.04 | 0.851 | 2.14 ±0.04 | 0.894 |
|  | Heat | 2.18 ±0.04 |  | 2.16 ±0.04 |  | 2.19 ±0.04 |  | 2.15 ±0.04 |  |
| Carotenoid | Control | 248 ±30.8 | 0.870 | 221 ±30.8 | 0.885 | 232 ±30.8 | 0.407 | 232 ±30.8 | 0.388 |
|  | Heat | 240 ±30.8 |  | 227 ±30.8 |  | 195 ±30.8 |  | 194 ±30.8 |  |

### Plant biomass

There were differences among genotypes in how aboveground biomass responded to the heatwave. Those differences were not fully consistent with the expected degrees of heat tolerance for the genotypes. There were significant differences in aboveground biomass at 26 DAS that aligned with expectations, for the heat resistant CB27 (+37% in response to heat) and heat sensitive IT86D-1010 (−21% in response to heat); however, aboveground biomass of Yacine and IT82E-18 showed no directional trend or significant response to the heat treatment (Figure 5), nor was belowground biomass impacted for any of the genotypes (Figure S4). At the control temperature, Yacine and IT86D-1010 were the genotypes that produced the highest total biomasses (8.3 g ± 0.5 and 7.6 g ± 0.5, respectively), followed by IT82E-18 (6.1 g ± 0.5), and CB27 was the smallest genotype (4.8 g ± 0.5); there was therefore no immediate support for the possibility that the amount of biomass change in response to heat could be explained by the relative masses of the genotypes.

**Figure 5.**
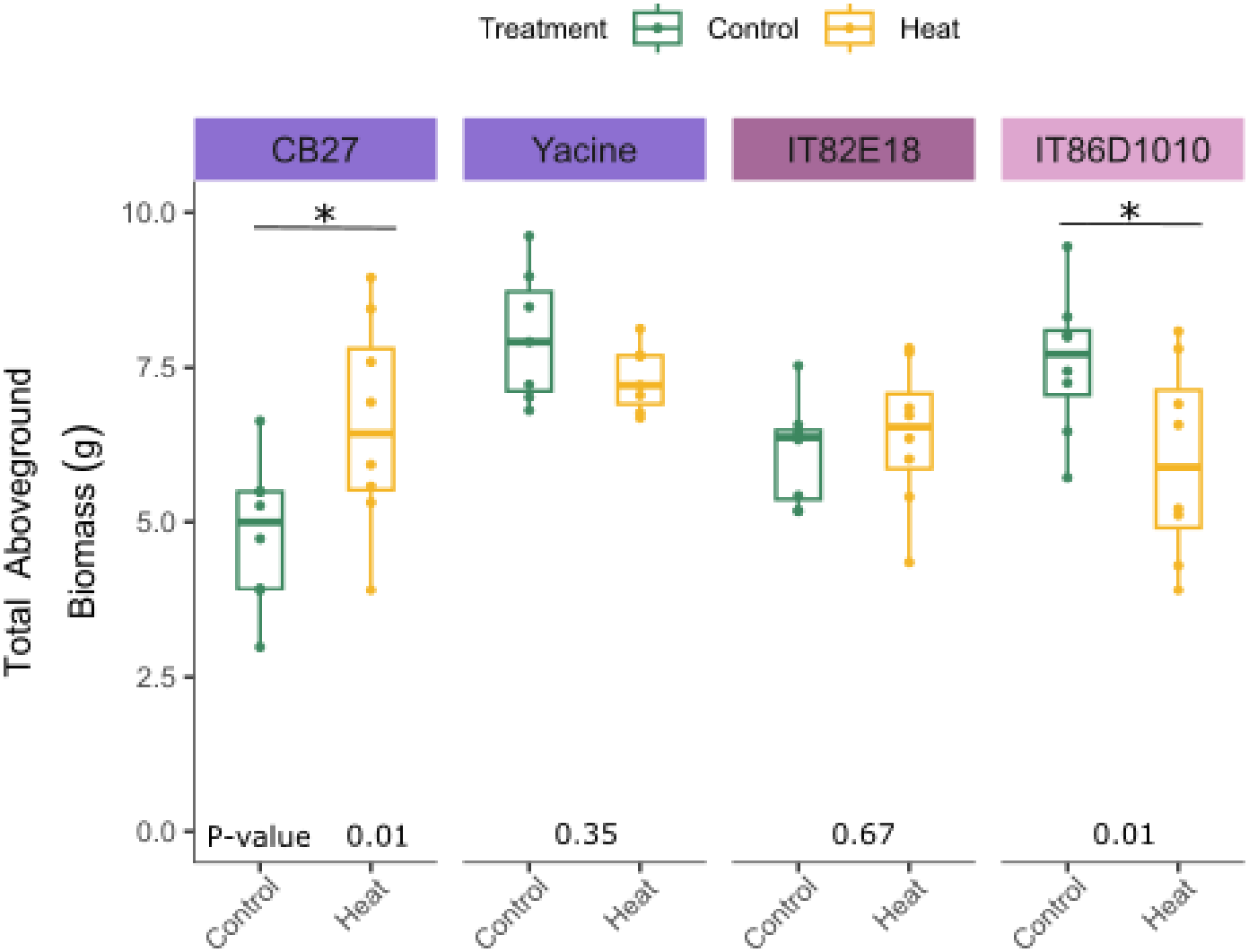
The total aboveground biomass for control (green) and heatwave (yellow) treatments of the four cowpea genotypes harvested 26 days after sowing. The box plot represents the median, first and third quartiles; whiskers extend from the quartiles to the maximum or minimum value not further than 1.5 times the interquartile range from the upper or lower quartiles. P-values indicate significant differences due to treatment effects. The title strip colours lavender, mauve and pink correspond to genotypes with low, medium and high sensitivity to heat respectively. Asterisks indicate significant differences at: *, *P* < 0.01; **, *P* < 0.001; ***, *P* < 0.0001.

## Discussion

Crop productivity is influenced by photosynthetic efficiency, and photosynthesis is susceptible to heat stress (Carmo-Silva et al., 2012; Hatfield and Prueger, 2015; Siebers et al., 2015). Understanding the factors that limit photosynthesis at high temperatures is necessary to understand how cowpea photosynthesis and productivity may respond under expected future heatwaves. For four cowpea genotypes tested using experimental heatwaves under controlled growth conditions, the direction of photosynthetic responses to heat aligned with expected differences in the resilience of those genotypes to heat stress; heat stress tolerant lines showed minor increases or no change in photosynthesis, whereas heat stress susceptible genotypes showed decreases in photosynthesis. Underpinning these responses, heat stress increased leaf conductance while temperature-normalised biochemical capacity decreased. By contrast with less resilient genotypes, the cowpea genotype CB27 maintained/marginally increased photosynthesis, sustained high *g_sw_* , and showed no significant decrease in either *V_cmax_*_,25°C_ or chlorophyll*_a_*_+*b*_ during a heatwave; however, *J_max_*_,25°C_ of CB27 decreased, as was the case for all four cowpea genotypes under heatwave conditions.

Compared with plants grown under control conditions, maintenance/marginal improvement of photosynthesis during heatwave conditions for the resilient genotype CB27 was aligned with improved biomass accumulation. For the genotype categorised as most susceptible to heat stress, IT86D-1010, biomass decreased in response to heat.

However, there was mixed evidence for a link between vegetative biomass accumulation and resilience of photosynthesis to heat stress; the genotype most susceptible to photosynthetic limitation during the heatwave, IT82E-18, showed no significant biomass response to heatwave conditions (Figure 6).

**Figure 6.**
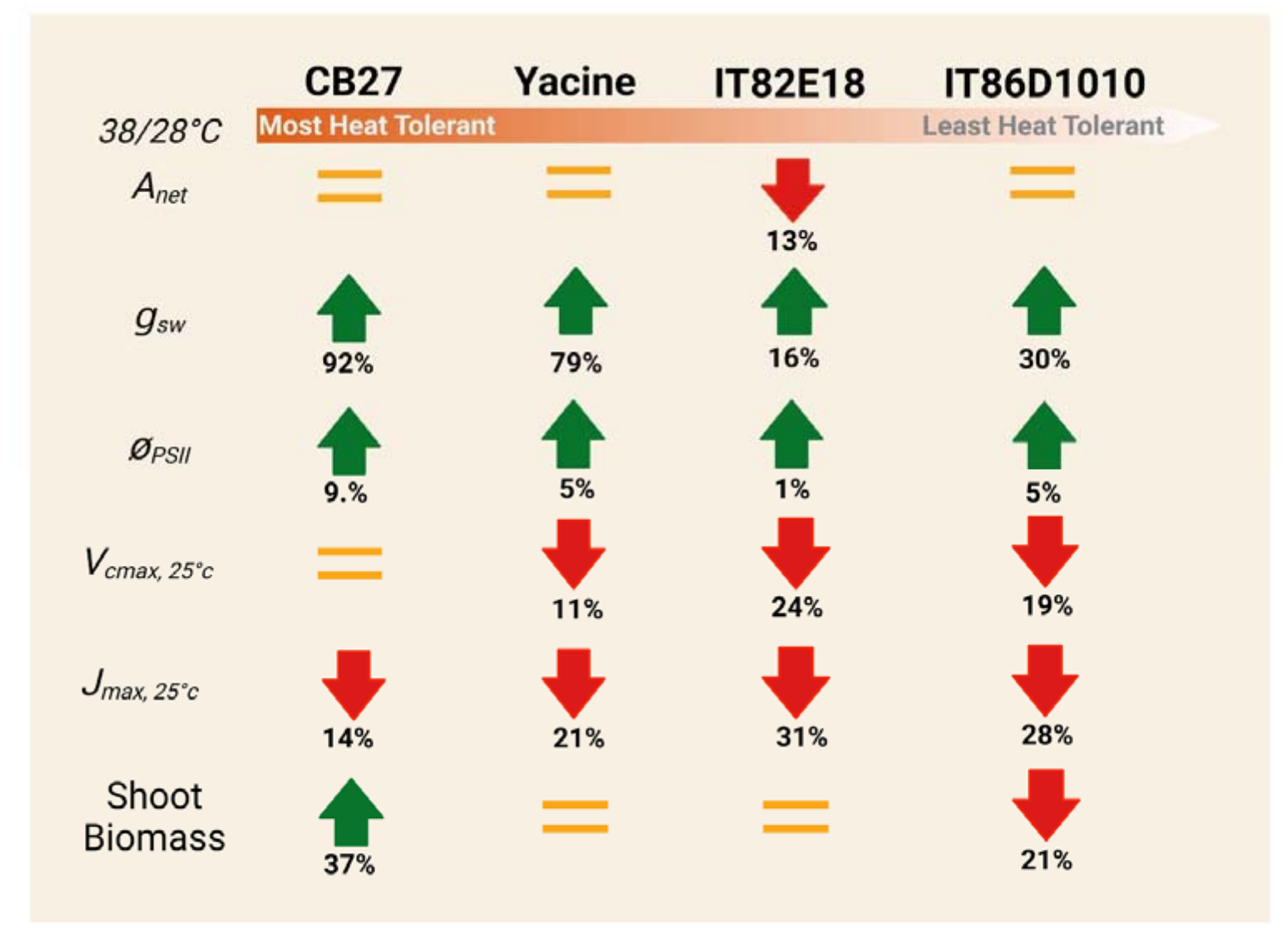
Summary of cowpea genotypes and their photosynthetic responses to a 5-day heatwave. Green arrows indicate increases in measured parameters, red arrows indicate decreases, and orange equal signs indicate no change. Percentages represent the relative increase or decrease in measured parameters in heat-treated plants compared with control plants.

The considerably increase in stomatal conductance (*g_sw_*) and intercellular CO_2_ (*C_i_*) among the genotypes with a corresponding decrease in intrinsic water use efficiency (*iWUE*) align with previous observations of leaf physiological responses to short term heat stress in cowpea (Osei-Bonsu et al., 2021). The study showed a smaller increase in *g_sw_* and similar scale increases in *C_i_* were associated with little change in *A_net_*. The suggestion arising from increased *C_i_* in these cases is that leaf conductance surpassed the capacity for CO_2_ assimilation through net photosynthesis (*A_net_*); *A_net_* and *g_sw_* became decoupled (Wong et al., 1979; Cui et al., 2006). There is some previous evidence that elevated temperatures increase *g_sw_* and contribute to such decoupling (Lu et al., 2000; Marchin et al., 2023), but *g_sw_* does not always respond to temperature increase (Cerasoli et al., 2014; Von Caemmerer and Evans, 2015; Soba et al., 2022). Inconsistencies in the response of *g_sw_* to heat may arise because of differences between experiments in how water availability is controlled. Chen et al. (2025) showed that, in the absence of drought, *g_sw_* increases with temperature when *T_leaf_* exceeds a genotype dependent temperature optimum, and Urban et al. (2017) and Ameye et al. (2012) observed increases in *g_sw_* with heat in trees and tree seedlings respectively under well-watered conditions. Similarly, in our experiments the heat induced increase in *g_sw_* and corresponding relaxation of diffusional constraints on photosynthesis were linked with a frequent watering regime that aimed to prevent water limitation. In conditions of combined heat and drought, diffusional constraints including drought-induced reduction in stomatal conductance (Carmo-Silva et al., 2012; Pirasteh-Anosheh et al., 2016; Zhu et al., 2021; Soba et al., 2022; Zheng et al., 2022) and/or mesophyll conductance (Flexas et al., 2006; Galmés et al., 2007) may become more important and mask or amplify biochemical limitations affecting photosynthesis.

IT82E-18 was the only one of the four genotypes that did not show a persistent increase in *g_sw_* during the heatwave. The genotype has been characterised as sensitive to terminal drought, combining a relatively low transpiration rate with a linear transpiration response to VPD, which contrasts with genotypes that conserve water at high VPD through a thresholded broken-stick transpiration response. In combination with these water use traits, the relatively high biomass of IT82E-18 also contributes to its sensitivity to drought in field experiments (Belko et al., 2013).

Evidence from our experiments that *g_sw_* of IT82E-18 is more sensitive to heat than the other genotypes we tested is surprising in the context of previously observed linear transpiration responses, and is not explained by high biomass because, at the relatively early growth stage used in our experiments, the four genotypes showed similar total biomass. Our results therefore suggest that IT82E-18 may show a specific response to elevated temperature, independent of VPD, that leads to stomatal closure. There is evidence that elevated temperatures can induce abscisic acid (ABA) accumulation (Hsieh et al., 2013; Sezgin Muslu and Kadıoğlu, 2021; Tao et al., 2022), which could be one mechanism capable of driving such a response.

The parallel pattern between Φ*_PSII_* , *g_sw_* , and *A_net_* observed across the genotypes, is consistent with the observation made by Osei-Bonsu et al. (2021) who measured the relatively thermotolerant genotype Yacine. In tomatoes, Pan et al. (2018) also observed that increases in Φ*_PSII_* occurred when elevated temperature was combined with elevated atmospheric CO_2_. They further demonstrated that heat stressed plants under high [CO_2_] decreased O_2_^−^ and H_2_O_2_ accumulation compared with heat stressed plants at ambient [CO_2_], protecting PSII against heat stress-induced Reactive Oxygen Species (ROS). Φ*_PSII_* is considered one of the most thermosensitive components of photosynthesis (Ahammed et al., 2021); however, the findings of Pan et al. (2018) suggest that increasing *g_sw_* and consequently higher *C_i_* could contribute to ROS reduction and improved or maintained Φ*_PSII_* . Higher Φ*_PSII_* is usually associated with improvement in photosynthesis (Maxwell and Johnson, 2000; Baker, 2008). In our study, significant increases in Φ*_PSII_* were not associated with significant increases in *A_net_*, in IT86D-1010 Φ*_PSII_* increased significantly despite marginal decreases in *A_net_* , and more generally, increases in Φ*_PSII_* were observed despite decreases in *V_cmax_*_,25°C_ for most and *J_max_*_,25°C_ for all genotypes that imply relative decreases in use of products from linear electron flow (LEF) (Wahid et al., 2007).

When there is low consumption of NADPH by the Calvin-Benson-Bassham (CBB) cycle under elevated temperatures, due to limited carboxylation rates, a mismatch arises between NADPH and ATP utilization and linear electron flow, leading to a buildup of excess reducing power that could damage the photosystems. To avoid this, accumulated electrons are donated to alternative electron flow systems (AEF): water-water cycle (WWC) and cyclic electron flow (CEF). The AEF acting as an electron sink dissipates electron flux to suppress damage of PSII, thereby maintaining or improving Φ*_PSII_* (Maruyama et al., 2017), and could partly explain opposite responses of Φ*_PSII_* and low *A_net_* where these were observed in this study. Furthermore, elevated Φ*_PSII_* relative to *A_net_* under heat has been associated to an increase in heat shock proteins that protect against damage (Heckathorn et al., 2002). Several studies (Schuster et al., 1988; Stapel et al., 1993; Heckathorn et al., 1998, 2002; Sanmiya et al., 2004) have shown that small heat shock proteins (sHSPs) are produced inside the chloroplast in response to a number of stresses, including heat-stress, protecting PSII; however, these studies associated photosynthetic efficiency with PSII efficiency without assessing its relationship with *A_net_*. On the other hand, heat sensitive IT82E-18 showed stable Φ*_PSII_* during the heatwave, a pattern that has previously been observed during a four-day heatwave affecting soybean (Soba et al., 2022). The result for IT82E-18 suggests that, although heat caused a decline in stomatal conductance in that genotype, the knock-on effect on leaf temperature was not sufficient to produce temperatures previously observed to affect Φ*_PSII_* in cowpea (Gjindali et al., 2025; Allakhverdiev et al., 2008).

Although Rubisco itself is relatively thermostable, Rubisco activase is heat-sensitive, and reductions in its activity can impair Rubisco activation and consequently decrease photosynthetic CO_2_ assimilation (Sharkey, 2005). Our results may indicate differences in Rubisco activation among genotypes under heat stress, with greater reductions in Rubisco activation potentially occurring in heat-sensitive genotypes during heatwave conditions. It is important to note that the relative contributions of biochemical and mesophyll-diffusion limitations could not be quantified independently. Estimates of apparent biochemical photosynthetic capacity derived from standard *A*/*C_i_* curves incorporate effects of *g_m_* because these estimates are based on intercellular CO_2_ concentration (C*_i_*) rather than the chloroplast CO_2_ concentration (C*_c_*). In actively photosynthesizing leaves, resistance to CO_2_ diffusion through the mesophyll influences the extent to which C*_c_* is lower than C*_i_*. Previous studies have also reported contrasting responses of *g_s_* and *g_m_* to environmental conditions (Hu et al., 2026). Heat-induced changes in *g_m_* may alter CO_2_ availability at the site of Rubisco carboxylation relative to the intercellular spaces and influence estimates of apparent biochemical photosynthetic capacity (Flexas et al., 2008). Bernacchi et al. (2002) demonstrated using tobacco that limitation due to *g_m_* increases with temperature; in our study, declines in apparent photosynthetic biochemical capacity may have resulted dur to temperature-induced effects on *g_m_*.

The lack of significant response in *A_net_* of CB27 and Yacine may reflect adaptation to cultivation in slightly warmer regions (Berry and Bjorkman, 1980). Plants adapted to warm temperatures may maintain *A_net_* despite lower Rubisco concentrations. Higher temperatures drive higher catalytic efficiency and optimized thermal responses in warm adapted plants, such that apparent reductions in temperature normalized *V_cmax_* and *J_max_* do not necessarily translate into reduced *A_net_* . Maintained *A_net_* in cowpea genotypes may therefore result from higher catalytic turnover, depending on the extent of downregulation and compensatory mechanisms (Way and Yamori, 2014). The genotype CB27, particularly bred for heat tolerance (Ehlers et al., 2000), was the only genotype to show no significant response of *V_cmax_*_,25°C_ to heat and compared with other genotypes in this study, may be maintaining its photosynthetic performance through higher Rubisco catalytic efficiency supported by high stomatal conductance at the heatwave temperature used in this study. Although evidence from Φ*_PSII_* suggests no decrease in photochemical efficiency in light reactions, the concurrent significant decrease in *J_max_*_,25°C_, which was consistent across the cowpea genotypes, implies reduction in the efficient utilization of light reaction products and implies relatively slower turnover of the CBB cycle (Yamori et al., 2014; Thomey et al., 2019). These findings suggest that integrating physiological assessments of biochemical photosynthetic capacity under heat stress provides a more comprehensive understanding of heat resilience in cowpea. In particular, the biochemical parameters showed greater consistency with the assigned heat-resilience profiles of the genotypes, whereas instantaneous gas-exchange measurements alone provided limited discrimination among genotypes.

The difference in biomass response to the heatwave observed between the two tolerant genotypes (CB27 and Yacine) is similar to an observation made by Angira (2016), who showed that elevated temperatures in both the field and greenhouse resulted in similar average yields for these genotypes even though Yacine is expected to be a higher biomass-producing genotype than CB27 under optimum growth temperatures. Angira (2016) also reported a zero yield for IT86D-1010 under elevated temperature, consistent with the decline in biomass we observed for the same genotype. Thus, the key dry vegetative biomass responses observed in our study broadly align with the genotype-specific heat tolerances classification based on yield reported by the study of Angira (2016). There is limited support for our hypothesis that reduced photosynthesis causes lower biomass. One explanation may be that the genotypes tested have different growth periods and maturity characteristics, which would modify the impacts of heatwaves on yield and biomass outcomes measured in the field. Our experimental design, which compared young, vegetative material, was more likely to highlight relative physiological resistance than differences in biomass outcomes that may rely on cumulative impacts of heat on growth and development. We observed heat-induced changes in photosynthetic performance at the vegetative stage, particularly gas-exchange (*A_net_*, *g_sw_* and Φ*_PSII_*) and biochemical-capacity (*V_cmax_* and *J_max_*) parameters. As part of this, the heat tolerance of CB27, which is consistent with its breeding history (Ehlers et al., 2000), was linked with both improved aboveground biomass and robust photosynthetic performance at the vegetative stage.

## Conclusion

Improving the photosynthetic efficiency of cowpea under heatwave conditions requires a detailed understanding of the underlying photosynthetic mechanisms and their diversity among genotypes. In this study, gas exchange measurements revealed that for most genotypes stomatal conductance increased during a heatwave under well-watered conditions. We also found that for all four genotypes tested, the apparent RuBP-regeneration limited temperature normalised rate of CO_2_ assimilation (*J_max_*_,25°C_) decreased in response to heat, and that three genotypes showed decreases in apparent temperature normalised Rubisco maximum carboxylation rates (*V_cmax_*_,25°C_). The least heat-sensitive genotype (CB27) showed no heat induced decline in *V_cmax_*_,25°C_ and slightly increased photosynthesis because of higher leaf temperatures driving increases in both achieved *V_cmax_* and leaf conductance. Because responses of early stage biomass to heat did not align with categorical genotype heat tolerance, there was no support for a direct relationship between photosynthetic decline and early-stage biomass reduction; however, measurement of photosynthetic performance while implementing an experimental heatwave at the vegetative stage correlated with resilience to heat stress, and enhancing the resilience to heat of *V_cmax_* and *J_max_* in cowpea may help to support sustained productivity of the crop in a future with increasing frequencies of heatwaves.

## Author Contributions

R.E. Biney carried out the experimental work, performed data analysis, and drafted the manuscript. E. Carmo-Silva and S. Taylor supervised the project, contributed to the conceptual design, and critically revised the manuscript. S. Taylor provided substantial subject-specific expertise and intellectual input. I. Robertson provided technical support, including control chamber setup and assistance with experimental procedures.

## Acknowledgments

We thank Haixia Yu and Nyxon Rockliffe-Fidler for their help with gas exchange measurements. Seed was kindly provided by Prof. Timothy J. Close (University California, Riverside) (CB27 and IT82E-18), Dr. Saba Mohammed (formerly a Senior Research Fellow at the Institute for Agricultural Research of Ahmadu Bello University in Nigeria, who sadly died in an accident in 2024) (Yacine) and the University of Illinois Urbana-Champaign (IT86D-1010).

## Data availability

Raw data files and analysis have been submitted to Zenodo repository: 10.5281/zenodo.19110914 Supporting Information

## Supporting Information

**Table S1: A/Ci curve measurements analyzed**

**Table S2: Statistical summary of steady-state gas exchange measurements on heatwave days**

**Table S3: Statistical summary of steady-state gas exchange measurements on recovery day**

**Table S4: Statistical summary of chlorophyll (SPAD) content**

**Figure S1: Experimental layout/experimental round and plant arrangements in growth cabinets**

**Figure S2: Pictures of cowpea plants on the last day of the experiment**

**Figure S3: Intrinsic Water Use Efficiency among genotypes**

**Figure S4: Aboveground and belowground biomass of genotype**

**Figure S5: A/Ci fitted curves for all plants measured**

