## Supplementary Information for "Biochemical constraints limit photosynthesis in cowpea under a heatwave"


Rebecca Effie Biney, Ingrid Robertson, Elizabete Carmo-Silva, and Sam Taylor

Lancaster University, Lancaster Environment Centre, Faculty of Science and Technology, United Kingdom


#### Contents


Table S1: Number of $A/Ci$ curve measurements analyzed

Table S2: Statistical summary of steady-state gas exchange measurements on heatwave days

Table S3: Statistical summary of steady-state gas exchange measurements on recovery day

Table S4: Statistical summary of chlorophyll (SPAD) content

Figure S1: Experimental layout/experimental round and plant arrangements in growth cabinets

Figure S2: Pictures of cowpea plants on the last day of the experiment

Figure S3: Intrinsic Water Use Efficiency among genotypes

Figure S4: Aboveground and belowground biomass of genotypes

Figure S5: $A/C_i$ fitted curves for all plants measured

**Table S1.** Total number of $AC_i$ curves analyzed per parameter, genotype, treatment, and measurement day.

| | Day1 | | Day3 | | Day5 | | Recovery | | Total Plants Analysed |
|---|---|---|---|---|---|---|---|---|---|
| | **Control** | **Heat** | **Control** | **Heat** | **Control** | **Heat** | **Control** | **Heat** | |
| ***Vcmax*** | | | | | | | | | |
| Yacine | 7 | 8 | 7 | 8 | 8 | 8 | 8 | 8 | 245 |
| CB27 | 7 | 8 | 7 | 8 | 8 | 7 | 8 | 7 | |
| IT82E-18 | 7 | 8 | 7 | 8 | 8 | 7 | 8 | 8 | |
| IT86D-1010 | 8 | 8 | 7 | 8 | 8 | 8 | 8 | 7 | |
| ***Jmax*** | | | | | | | | | |
| Yacine | 7 | 8 | 7 | 8 | 8 | 8 | 8 | 8 | 242 |
| CB27 | 7 | 8 | 7 | 8 | 8 | 7 | 8 | 7 | |
| IT82E-18 | 6 | 8 | 7 | 8 | 8 | 7 | 8 | 8 | |
| IT86D-1010 | 8 | 8 | 7 | 7 | 8 | 8 | 8 | 6 | |
| ***TPU*** | | | | | | | | | |
| Yacine | 7 | 7 | 7 | 7 | 6 | 7 | 5 | 4 | 222 |
| CB27 | 7 | 6 | 6 | 7 | 8 | 7 | 5 | 7 | |
| IT82E-18 | 7 | 8 | 7 | 7 | 8 | 6 | 8 | 7 | |
| IT86D-1010 | 8 | 8 | 7 | 8 | 8 | 8 | 8 | 6 | |

**Table S2.** Statistical summary of gas exchange responses normalized at 25 ℃ for the experimental factors: day, treatment, genotype, and their interactions during the heatwave (Days 1-5). Asterisks indicate significance at: *, $p < 0.01$; **, $p < 0.001$; ***, $p < 0.0001$.

| Variation source | $A_{net}$ ($\mu mol\ m^{-2}\ s^{-1}$) | $g_{sw}$ ($mol\ m^{-2}\ s^{-1}$) | $\Phi_{PSII}$ | $C_i$ ($\mu mol\ mol^{-1}$) | $WUE_i$ ($\mu mol\ mol^{-1}$) |
| --- | --- | --- | --- | --- | --- |
| Treatment | 0.188 | <0.0001*** | <0.0001*** | <0.0001*** | < 0.0001*** |
| Day | <0.0001*** | <0.0001*** | <0.0001*** | <0.0001*** | 0.0002*** |
| Genotype | 0.0004*** | 0.0005*** | 0.072 | 0.0001*** | 0.0001*** |
| Treatment×Day | 0.471 | 0.531 | 0.39 | 0.781 | 0.723 |
| Treatment×Genotype | 0.01* | 0.037* | 0.093 | 0.022 | 0.013* |
| Day×Genotype | 0.032* | 0.177 | 0.078 | 0.068 | 0.076 |
| Trt×Day×Genotype | 0.669 | 0.473 | 0.522 | 0.322 | 0.364 |

**Table S3.** Statistical summary of gas exchange responses for the experimental factors; treatment and genotype, and their interaction on the recovery day. Asterisks indicate significance at: *, $p < 0.01$; **, $p < 0.001$; ***, $p < 0.0001$.

| **Variation source** | $A_{net}$ ($\mu mol\ m^{-2}\ s^{-1}$) | $g_{sw}$ ($mol\ m^{-2}\ s^{-1}$) | $\Phi_{PSII}$ | $C_i$ ($\mu mol\ mol^{-1}$) | $WUE_i$ ($\mu mol\ mol^{-1}$) |
| --- | --- | --- | --- | --- | --- |
| Treatment | 0.885 | 0.687 | 0.257 | 0.548 | 0.387 |
| Genotype | <0.0001*** | 0.028* | <0.0001*** | 0.055 | 0.027* |
| Treatment × Genotype | 0.029* | 0.065 | 0.003** | 0.327 | 0.244 |

**Table S4.** Statistical summary of chlorophyll content for the experimental factors; day, treatment, genotype, and their interaction. Asterisks indicate significance at: *, $p < 0.01$; **, $p < 0.001$; ***, $p < 0.0001$.

| Variation source | Chlorophyll Content (CCI) |
| --- | --- |
| Treatment | <0.0001*** |
| Day | <0.0001*** |
| Genotype | <0.0001*** |
| Day × Treatment | <0.0001*** |
| Day × Genotype | 0.001** |
| Treatment × Genotype | 0.023* |
| Treatment × Day × Genotype | 0.028* |

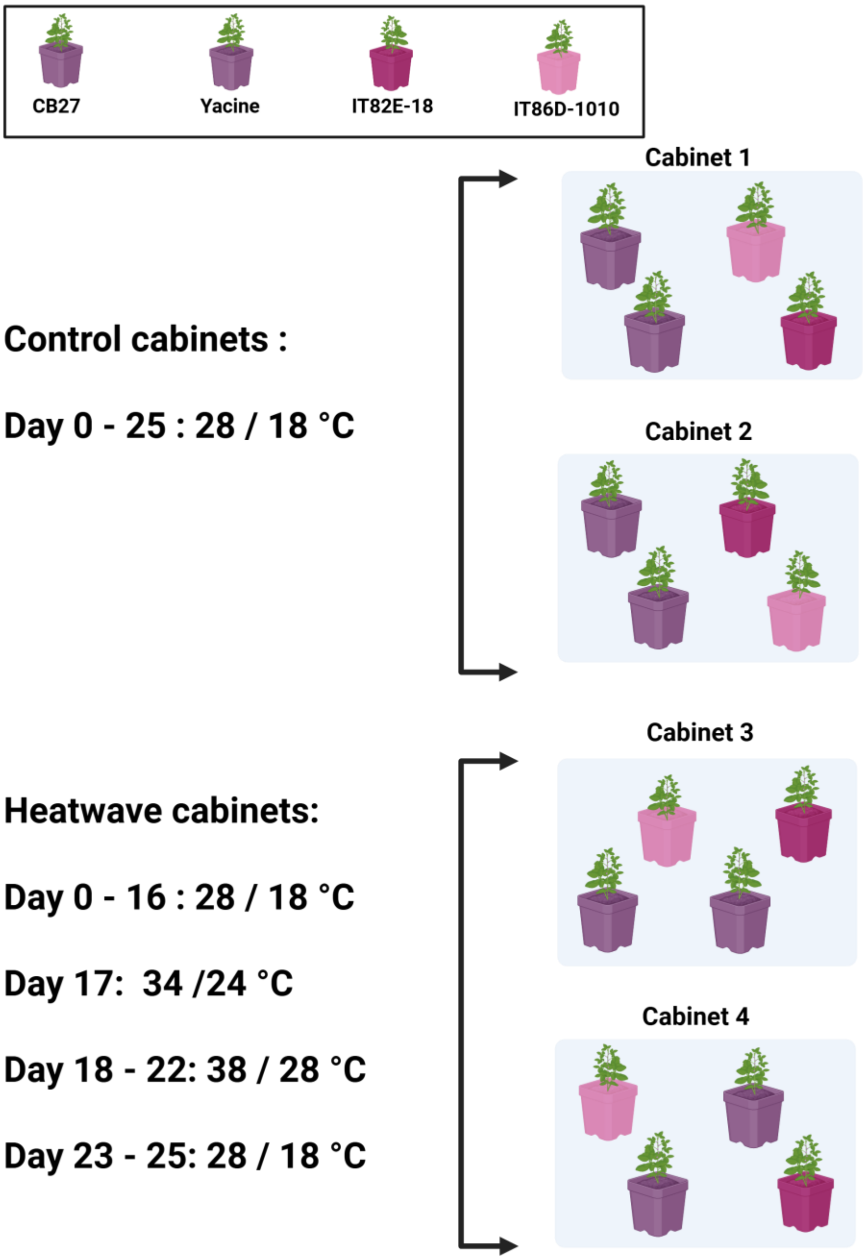



**Figure S1.** The layout of experiment 1 repeated 4 times with the position of genotypes inside the cabinets randomized, showing the genotype arrangements in the growth cabinets and the day/night temperature changes. Each genotype/cabinet represents a biological replicate.

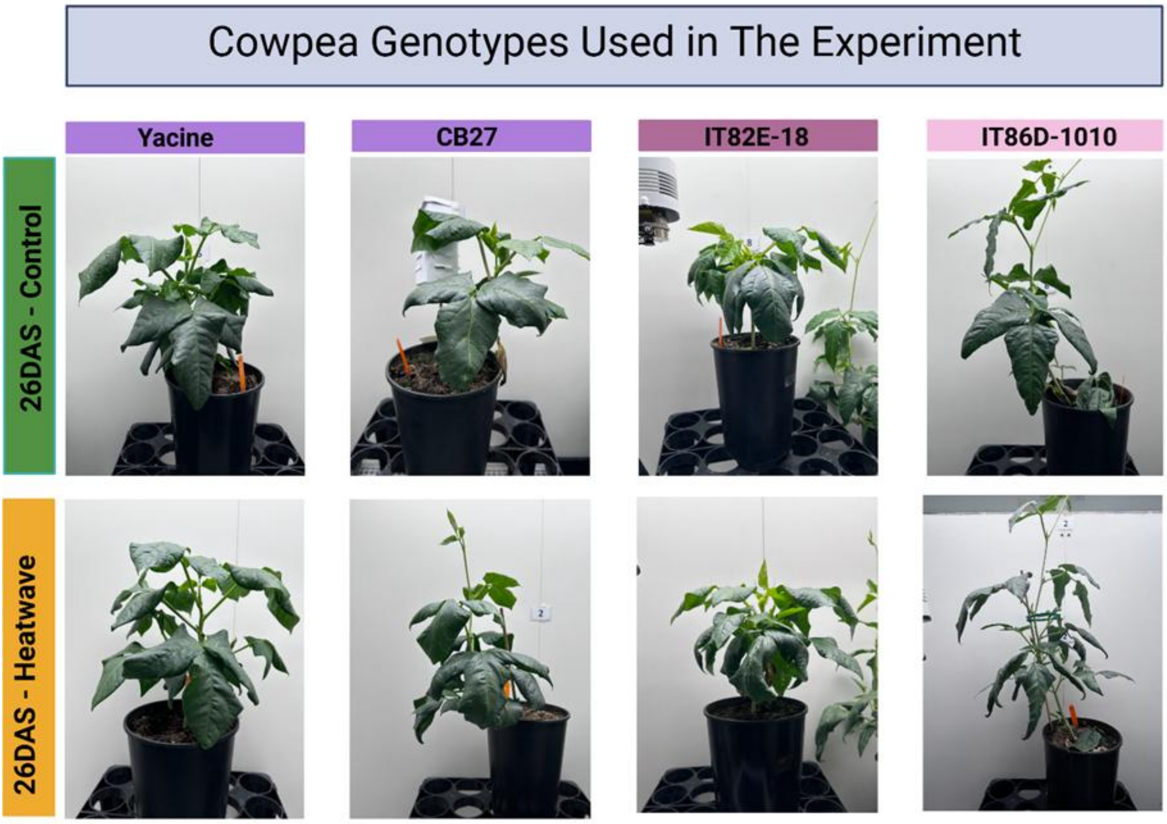


**Figure S2.** Appearance, indicative of growth stage and physiological state, at 26 days after sowing of control (top panels) and heatwave-treated plants (bottom panels) after the 5-day heatwave period. An example plant is shown for each genotype. CB27 and Yacine have high resilience to heat; IT82E-18 has a medium sensitivity to heat; IT86D-1010 has a high sensitivity to heat.

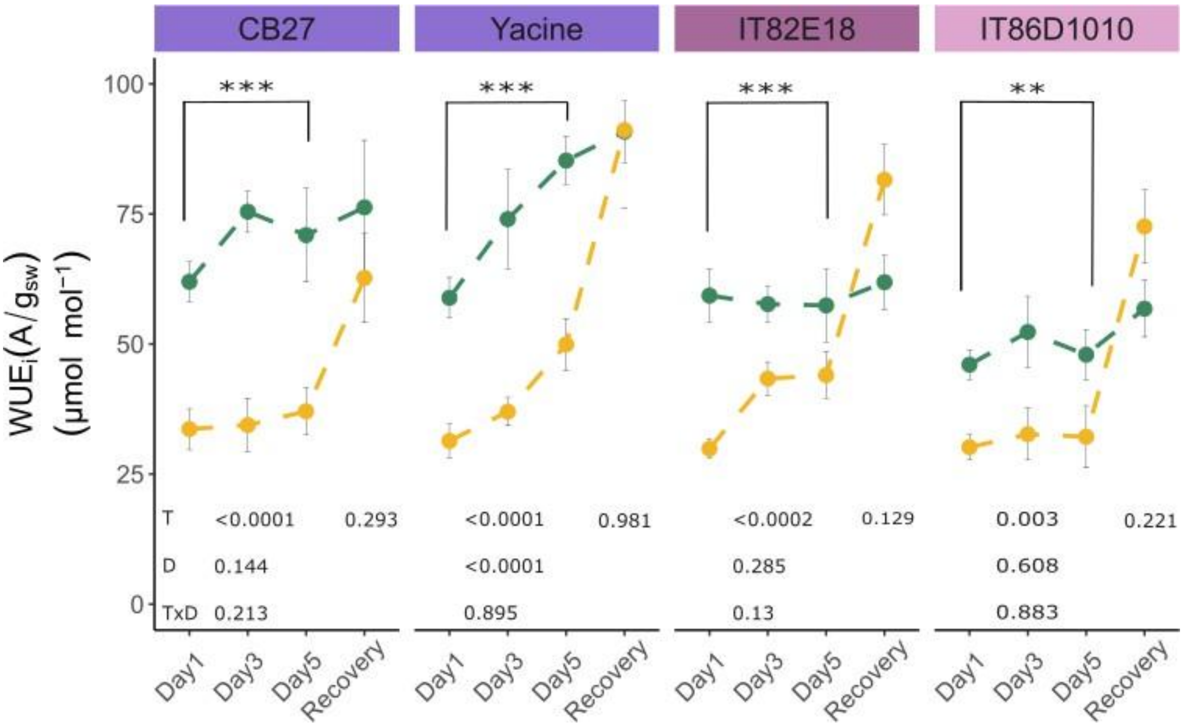


**Figure S3.** The intrinsic Water Use Efficiency ($WUE_i$ ($\mu mol \; mol^{-1}$) of heat tolerant (Yacine, CB27) and heat sensitive (IT82E-18, IT86D-1010) cowpea genotypes at control (28 / 18 °C, green) and heatwave (38 / 28 °C, yellow) temperatures on days 1, 3 and 5 of a 5-day heatwave, and third day of recovery. Shown are mean values ± SE (N = 8). Asterisks indicate significance at: *, $p < 0.01$; **, $p < 0.001$; ***, $p < 0.0001$. P-values for treatment (T), day (D), and their interactions (T × D) represent variations observed during the heatwave days (1-5) only.

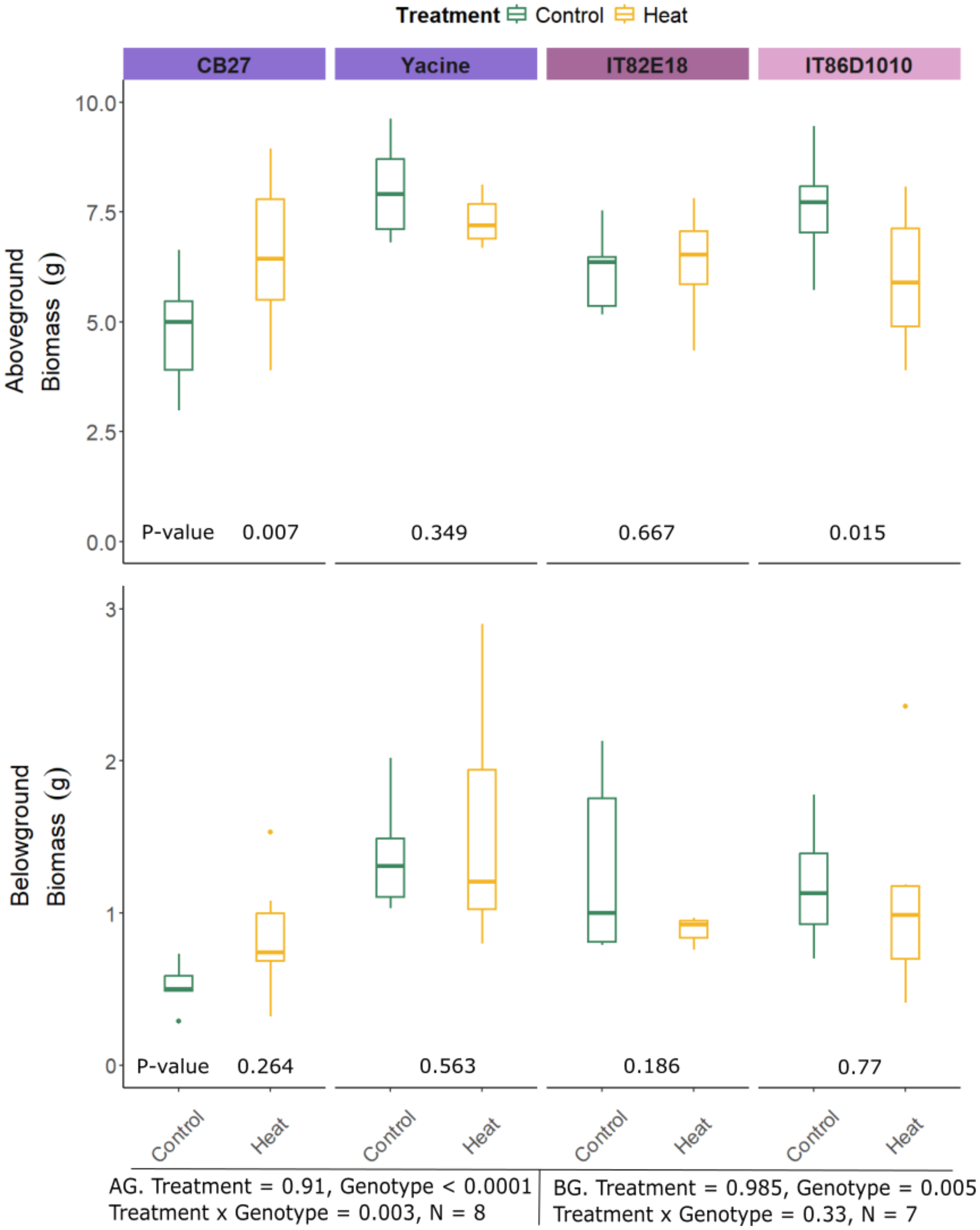


**Figure S4.** The (A) Aboveground biomass and (B) belowground biomass for control (green) and heatwave (yellow) treatments of the four cowpea genotypes harvested at 26 days after sowing. The box plot represents the median, first and third quartiles (25th and 75th percentiles) and the whiskers extends from the maximum or minimum value, not further than the 1.5 times the interquartile range from the quartiles.

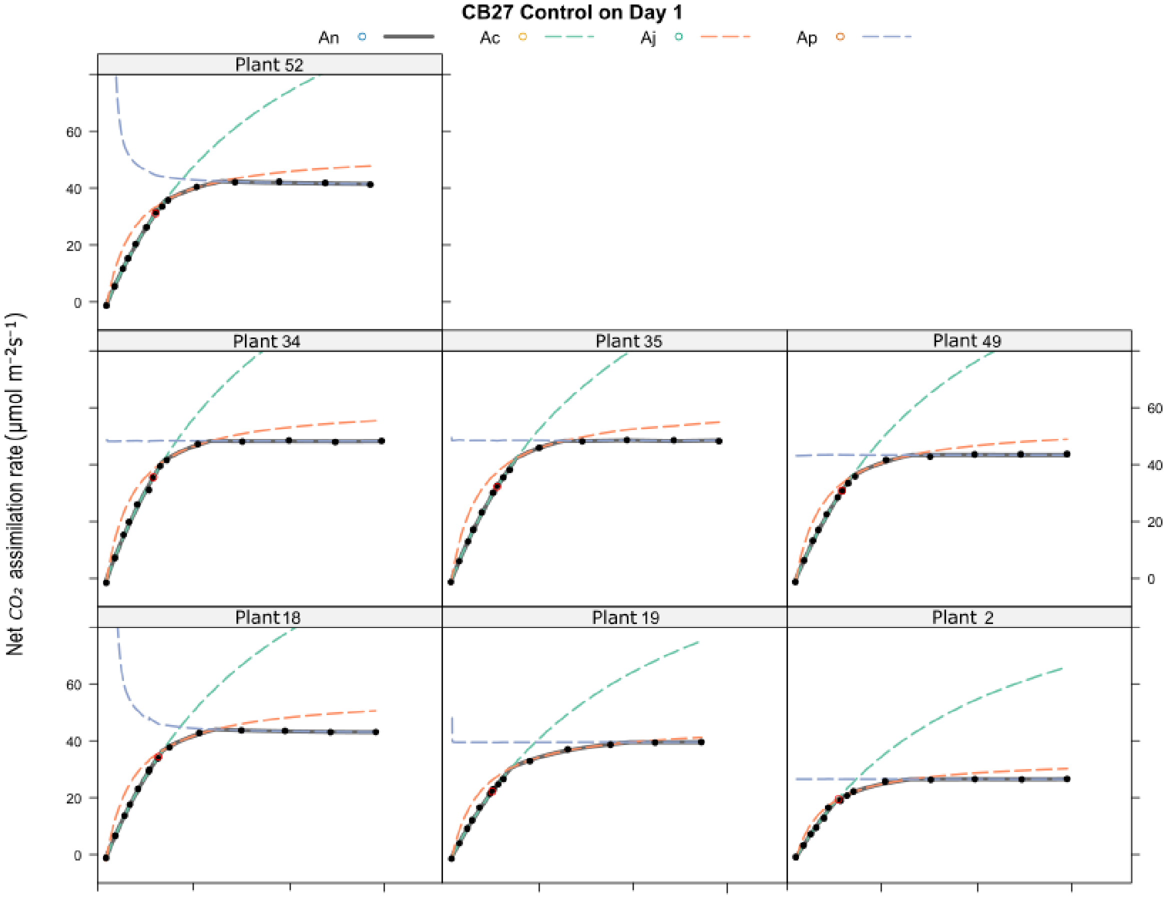

CB27 Control on Day 1
An
Ac
Aj
Ap
Net $CO_2$ assimilation rate ($\mu mol\ m^{-2} s^{-1}$)
Plant 52
Plant 34
Plant 35
Plant 49
Plant 18
Plant 19
Plant 2
0 20 40 60


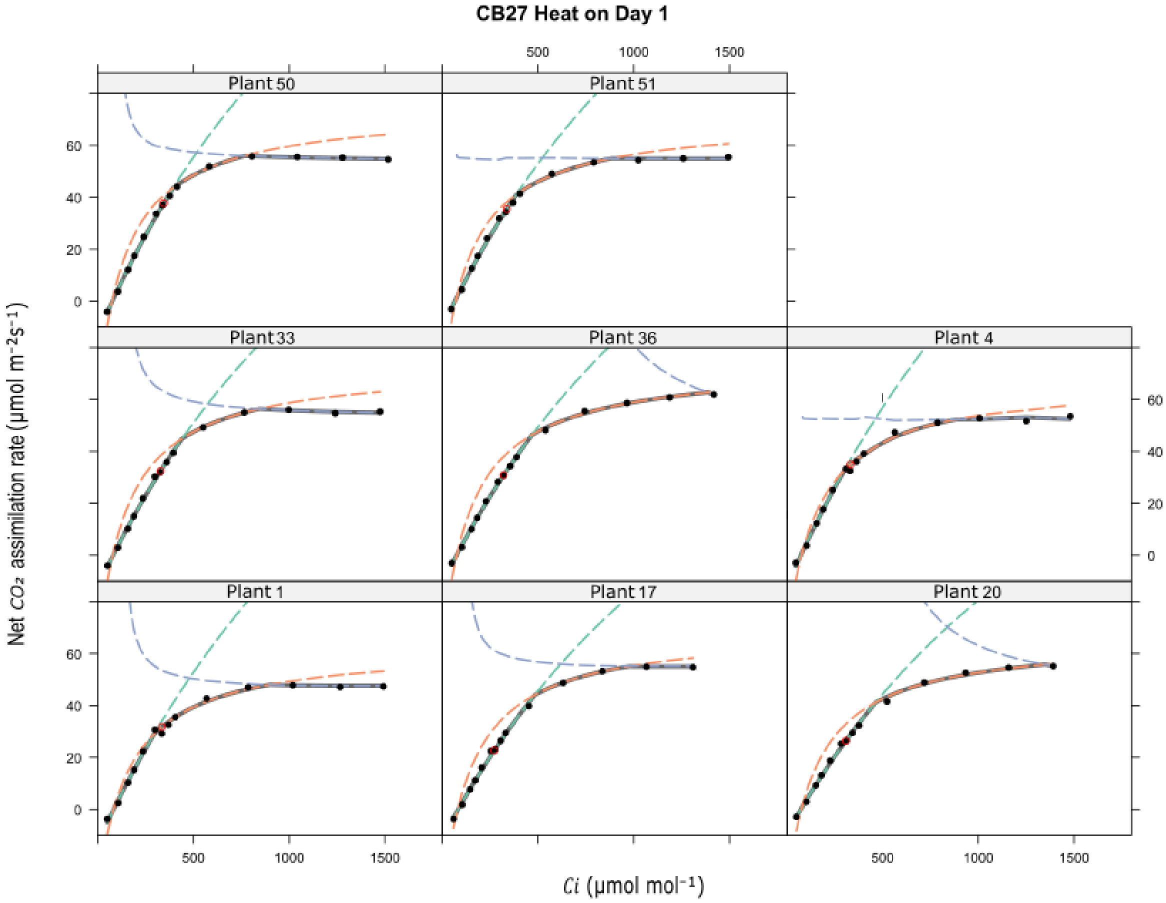

CB27 Heat on Day 1
Net $CO_2$ assimilation rate ($\mu mol\ m^{-2} s^{-1}$)
Plant 50
Plant 51
Plant 33
Plant 36
Plant 4
Plant 1
Plant 17
Plant 20
0 20 40 60
500 1000 1500
$Ci$ ($\mu mol\ mol^{-1}$)

**CB27 Control on Day 3**

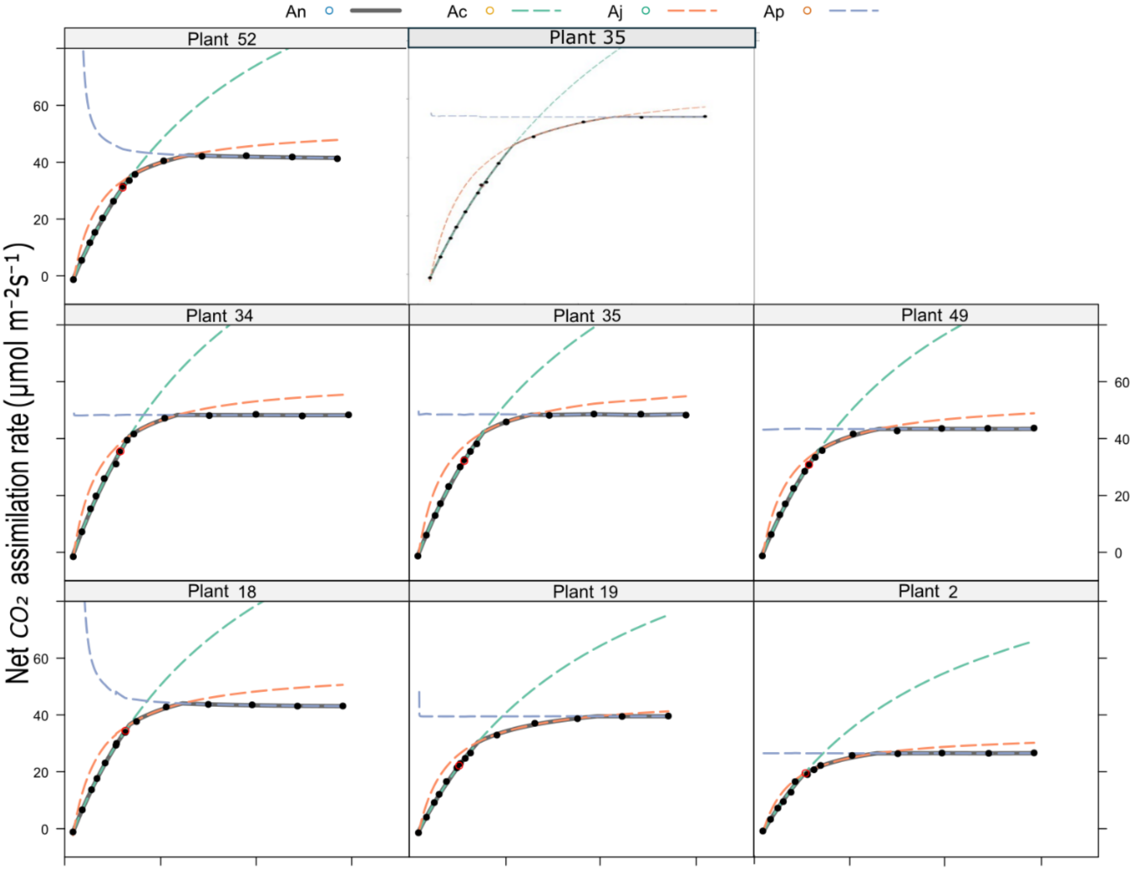



**CB27 Heat on Day 3**

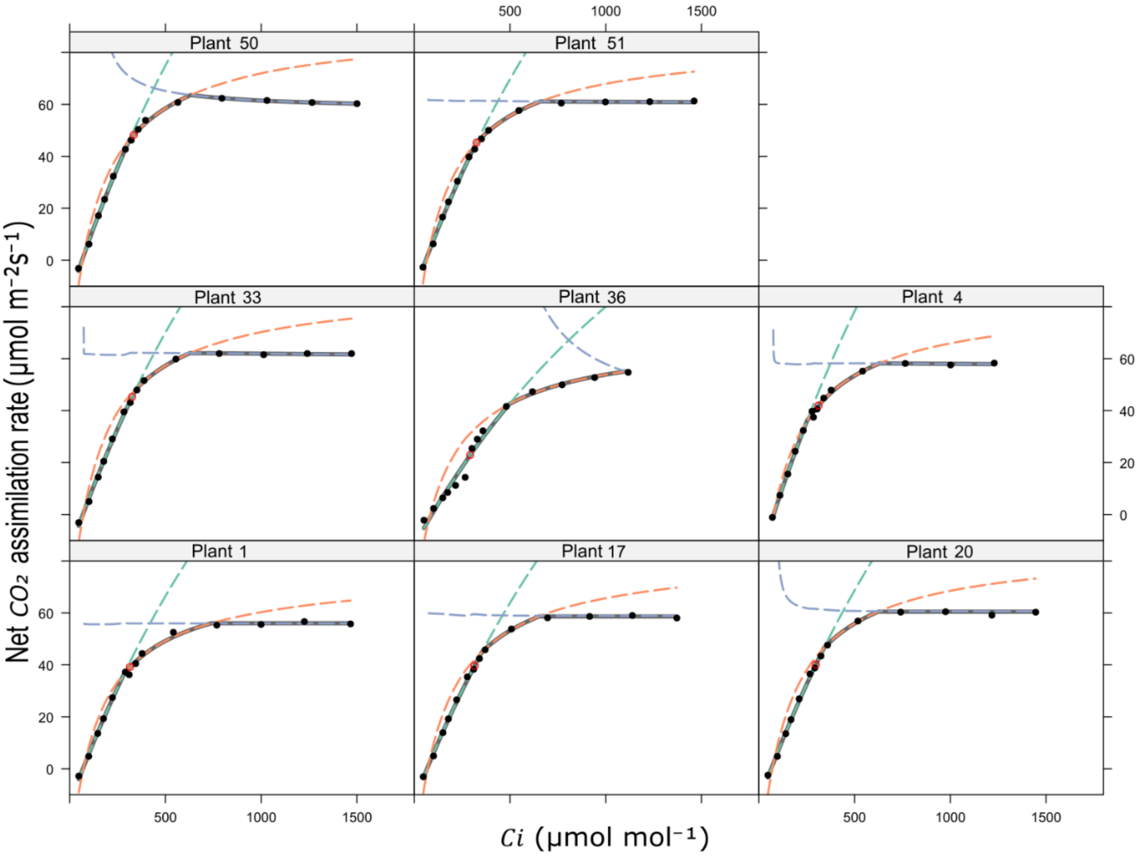

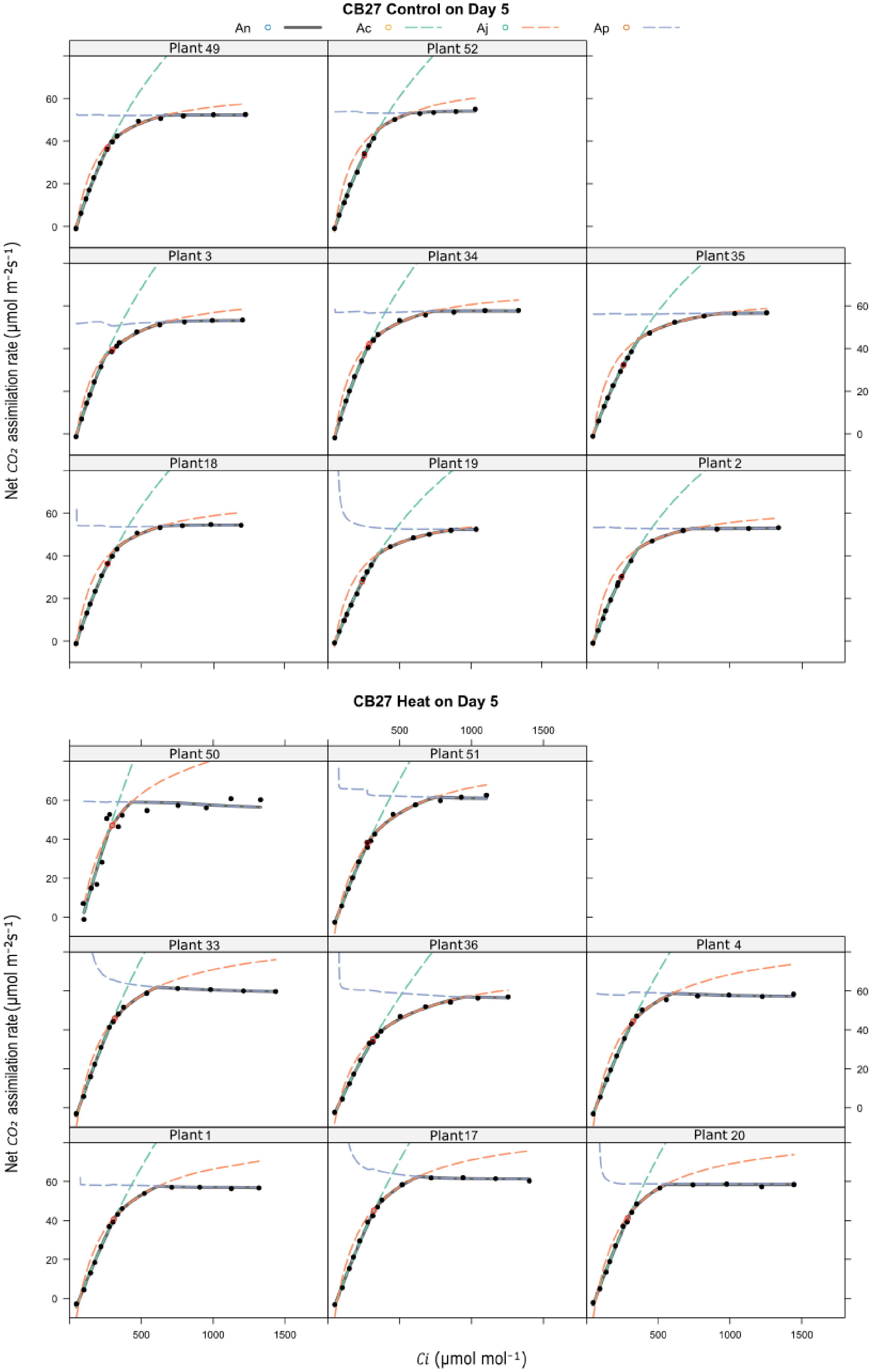


CB27 Control on Day 5
An
Ac
Aj
Ap
Net $CO_2$ assimilation rate (µmol $m^{-2}s^{-1}$)
Plant 49
Plant 52
Plant 3
Plant 34
Plant 35
Plant 18
Plant 19
Plant 2
0 20 40 60
CB27 Heat on Day 5
Net $CO_2$ assimilation rate (µmol $m^{-2}s^{-1}$)
Plant 50
Plant 51
Plant 33
Plant 36
Plant 4
Plant 1
Plant 17
Plant 20
0 20 40 60
500 1000 1500
$Ci$ (µmol $mol^{-1}$)

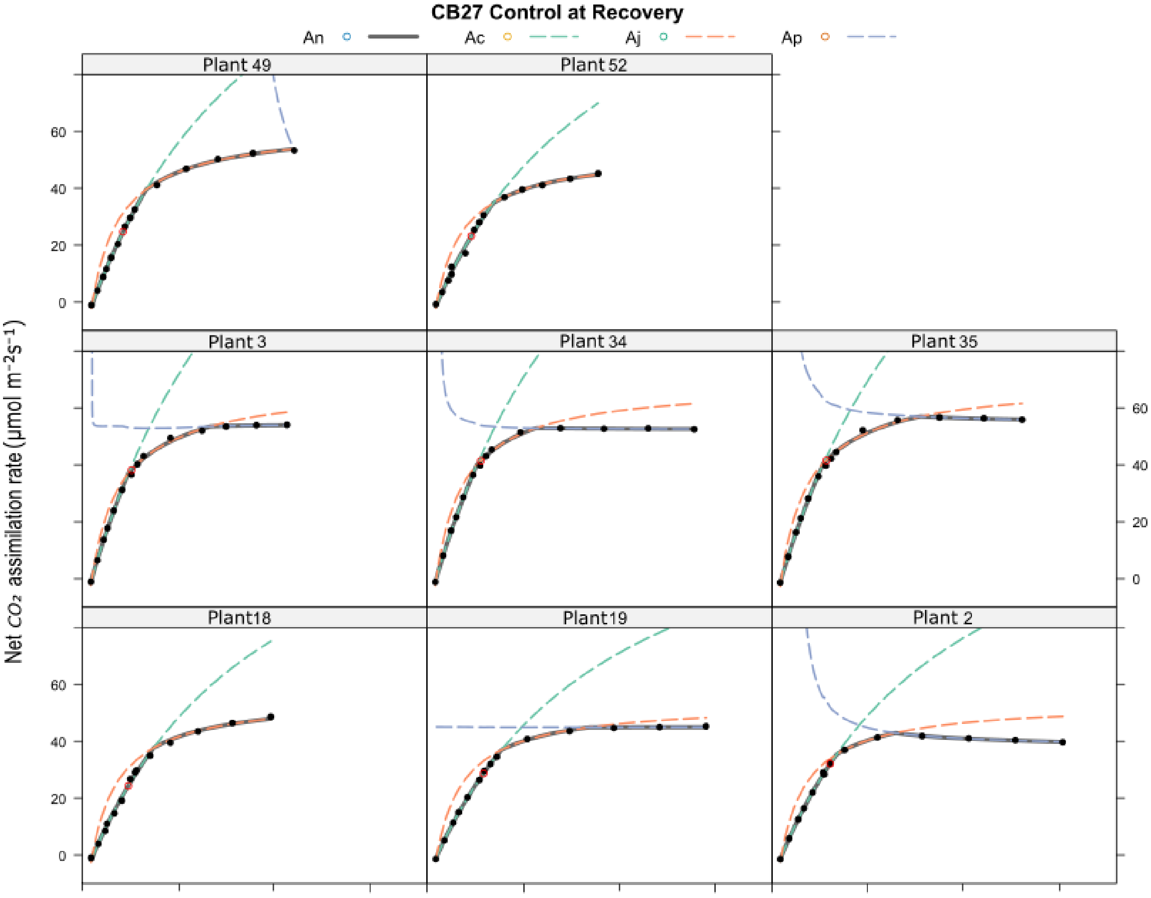

CB27 Control at Recovery
An
Ac
Aj
Ap
Plant 49
Plant 52
Plant 3
Plant 34
Plant 35
Plant 18
Plant 19
Plant 2
Net $CO_2$ assimilation rate (µmol $m^{-2}s^{-1}$)
0 20 40 60


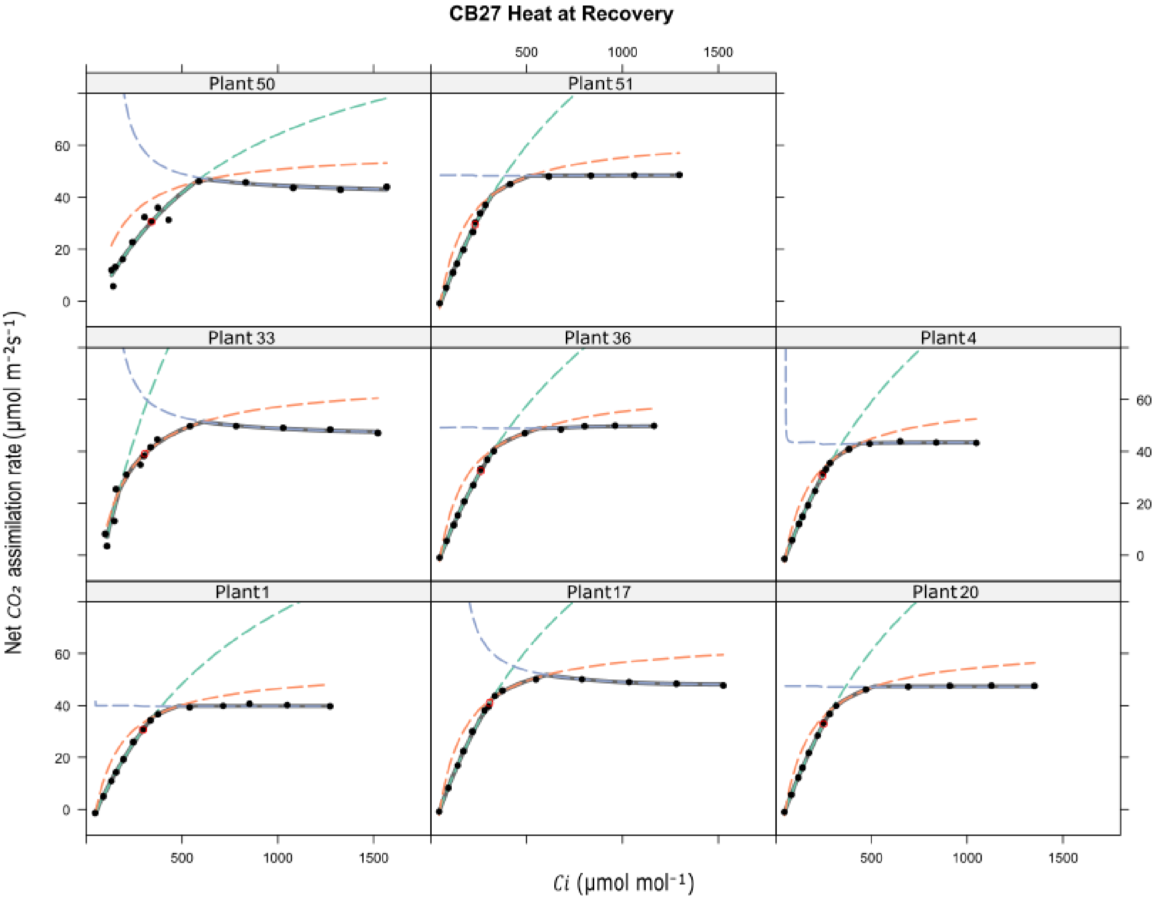

CB27 Heat at Recovery
Plant 50
Plant 51
Plant 33
Plant 36
Plant 4
Plant 1
Plant 17
Plant 20
Net $CO_2$ assimilation rate (µmol $m^{-2}s^{-1}$)
0 20 40 60
500 1000 1500
$Ci$ (µmol $mol^{-1}$)

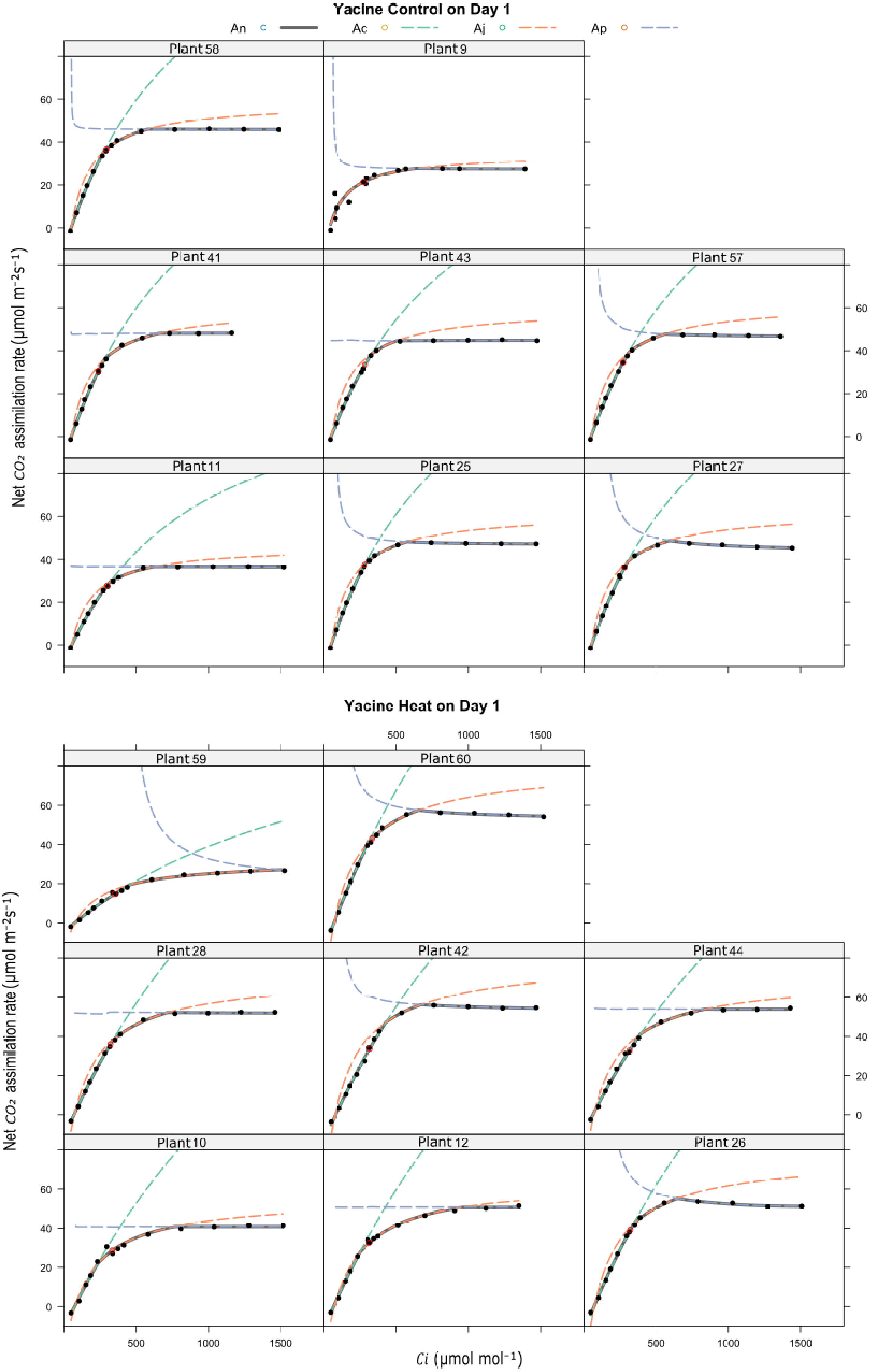

Yacine Control on Day 1
An
Ac
Aj
Ap
Plant 58
Plant 9
Plant 41
Plant 43
Plant 57
Plant 11
Plant 25
Plant 27
Net $CO_2$ assimilation rate (µmol $m^{-2}s^{-1}$)
0 20 40 60
0 20 40 60
0 20 40 60
Yacine Heat on Day 1
500 1000 1500
Plant 59
Plant 60
Plant 28
Plant 42
Plant 44
Plant 10
Plant 12
Plant 26
Net $CO_2$ assimilation rate (µmol $m^{-2}s^{-1}$)
0 20 40 60
0 20 40 60
0 20 40 60
500 1000 1500
500 1000 1500
$Ci$ (µmol $mol^{-1}$)

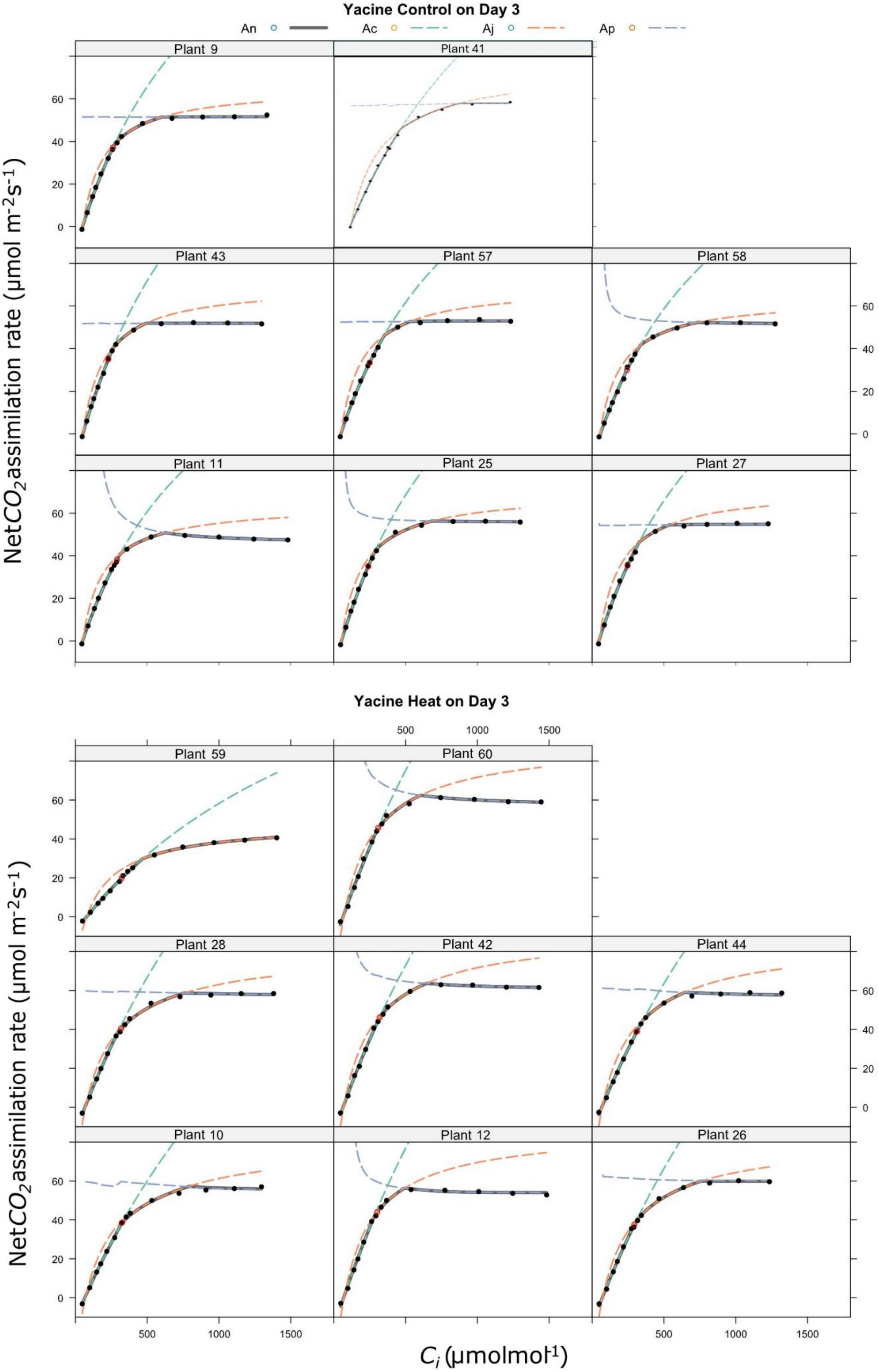


Yacine Control on Day 3
An
Ac
Aj
Ap
Net$CO_2$ assimilation rate (µmol $m^{-2}s^{-1}$)
Plant 9
Plant 41
Plant 43
Plant 57
Plant 58
Plant 11
Plant 25
Plant 27
60
40
20
0
60
40
20
0
60
40
20
0
Yacine Heat on Day 3
500
1000
1500
Net$CO_2$ assimilation rate (µmol $m^{-2}s^{-1}$)
Plant 59
Plant 60
Plant 28
Plant 42
Plant 44
Plant 10
Plant 12
Plant 26
60
40
20
0
60
40
20
0
60
40
20
0
500
1000
1500
500
1000
1500
$C_i$ (µmol$mol^{-1}$)

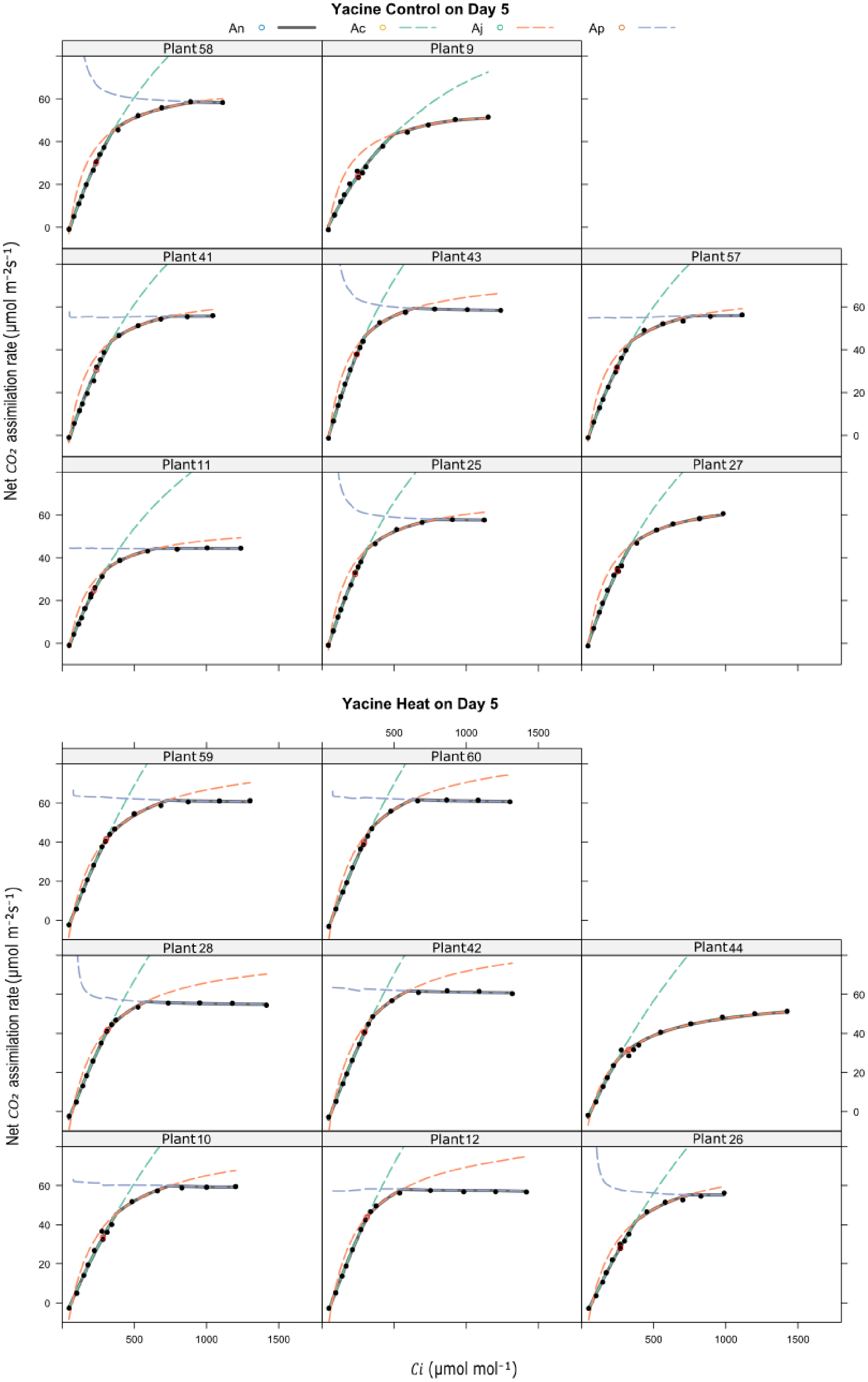

Yacine Control on Day 5
An
Ac
Aj
Ap
Plant 58
Plant 9
Plant 41
Plant 43
Plant 57
Plant 11
Plant 25
Plant 27
Net $CO_2$ assimilation rate (µmol $m^{-2}s^{-1}$)
0 20 40 60
Yacine Heat on Day 5
Plant 59
Plant 60
Plant 28
Plant 42
Plant 44
Plant 10
Plant 12
Plant 26
Net $CO_2$ assimilation rate (µmol $m^{-2}s^{-1}$)
0 20 40 60
500 1000 1500
$Ci$ (µmol $mol^{-1}$)

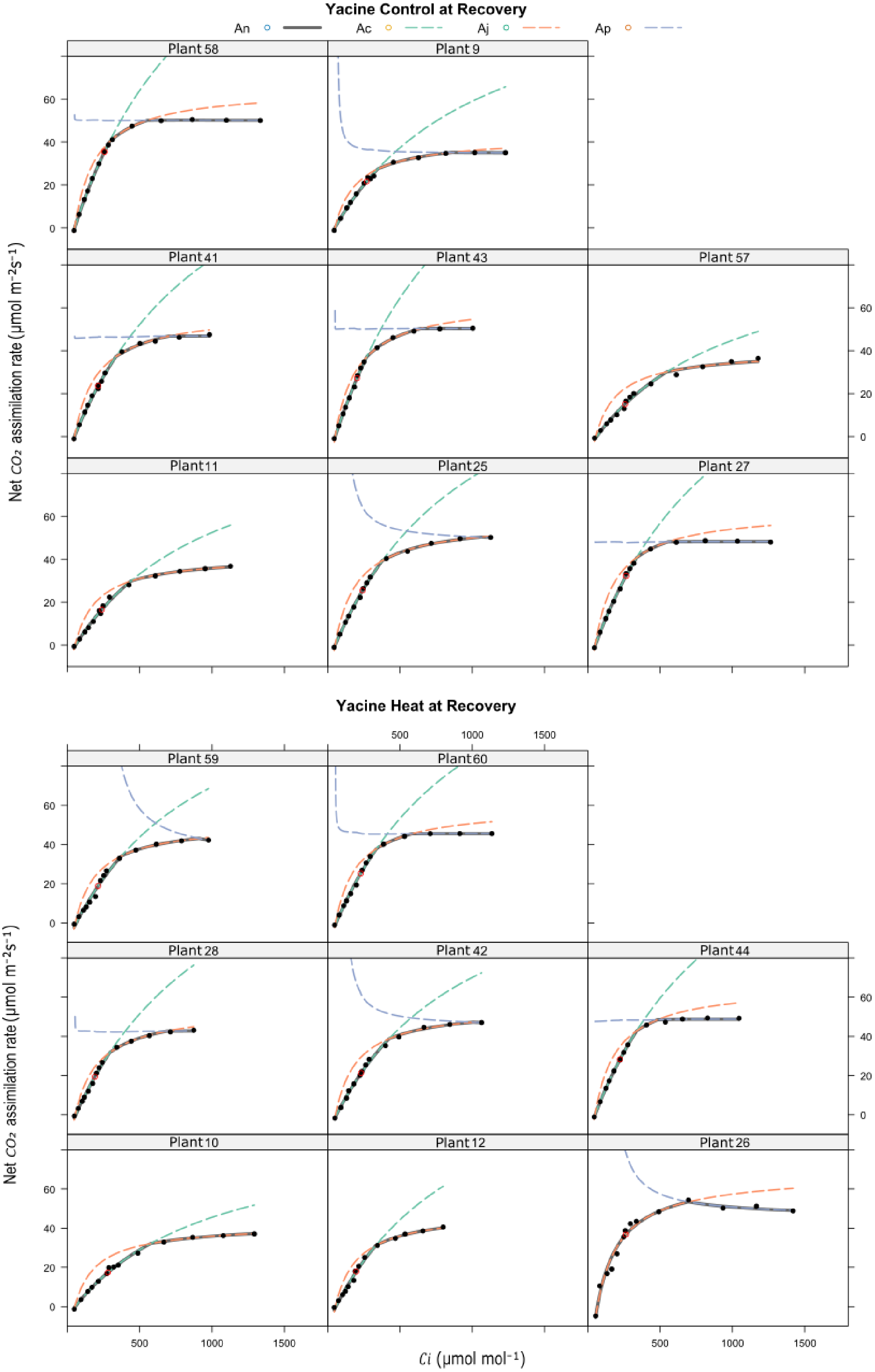

Yacine Control at Recovery
An
Ac
Aj
Ap
Plant 58
Plant 9
Plant 41
Plant 43
Plant 57
Plant 11
Plant 25
Plant 27
Net $CO_2$ assimilation rate (µmol $m^{-2}s^{-1}$)
0 20 40 60
Yacine Heat at Recovery
500 1000 1500
Plant 59
Plant 60
Plant 28
Plant 42
Plant 44
Plant 10
Plant 12
Plant 26
Net $CO_2$ assimilation rate (µmol $m^{-2}s^{-1}$)
0 20 40 60
500 1000 1500
$Ci$ (µmol $mol^{-1}$)

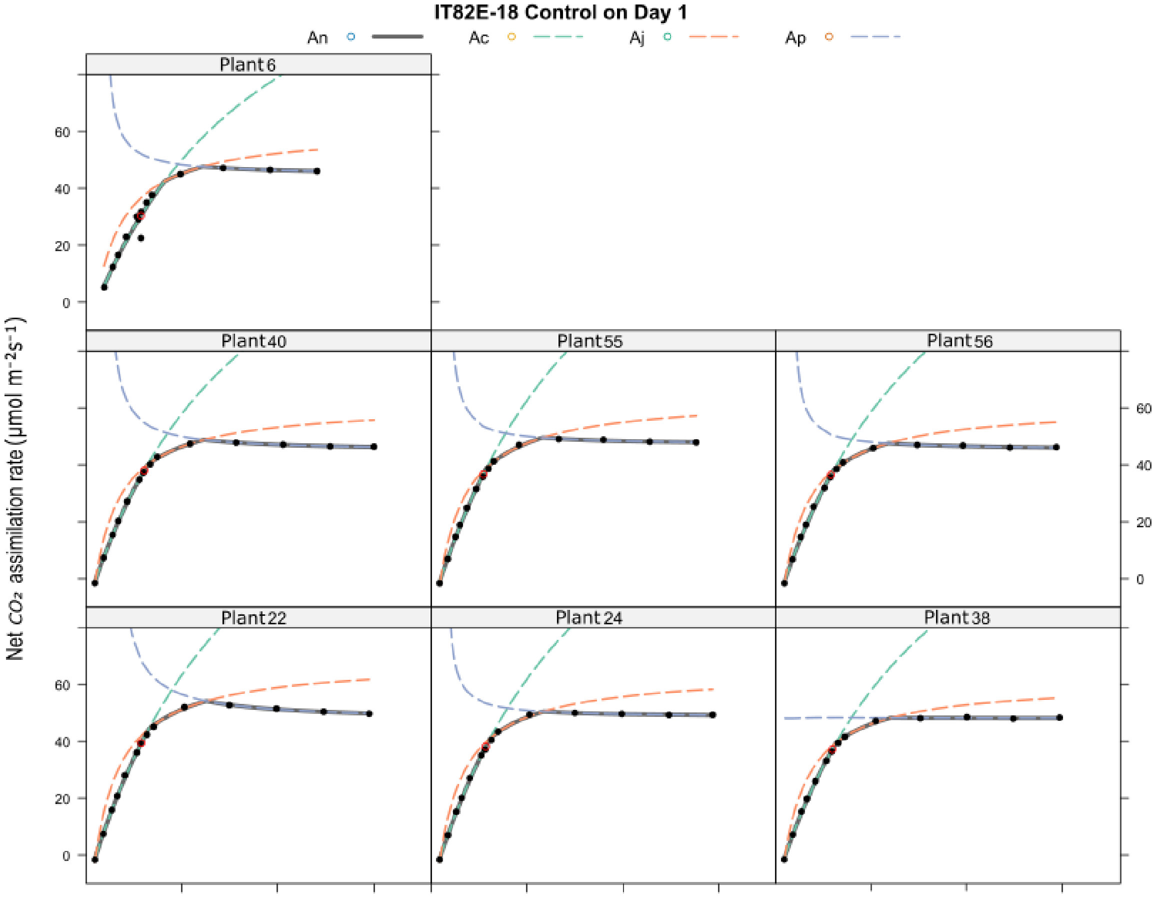

IT82E-18 Control on Day 1
An
Ac
Aj
Ap
Plant 6
Plant 40
Plant 55
Plant 56
Plant 22
Plant 24
Plant 38
Net $CO_2$ assimilation rate (µmol $m^{-2}s^{-1}$)
60
40
20
0
60
40
20
0
60
40
20
0


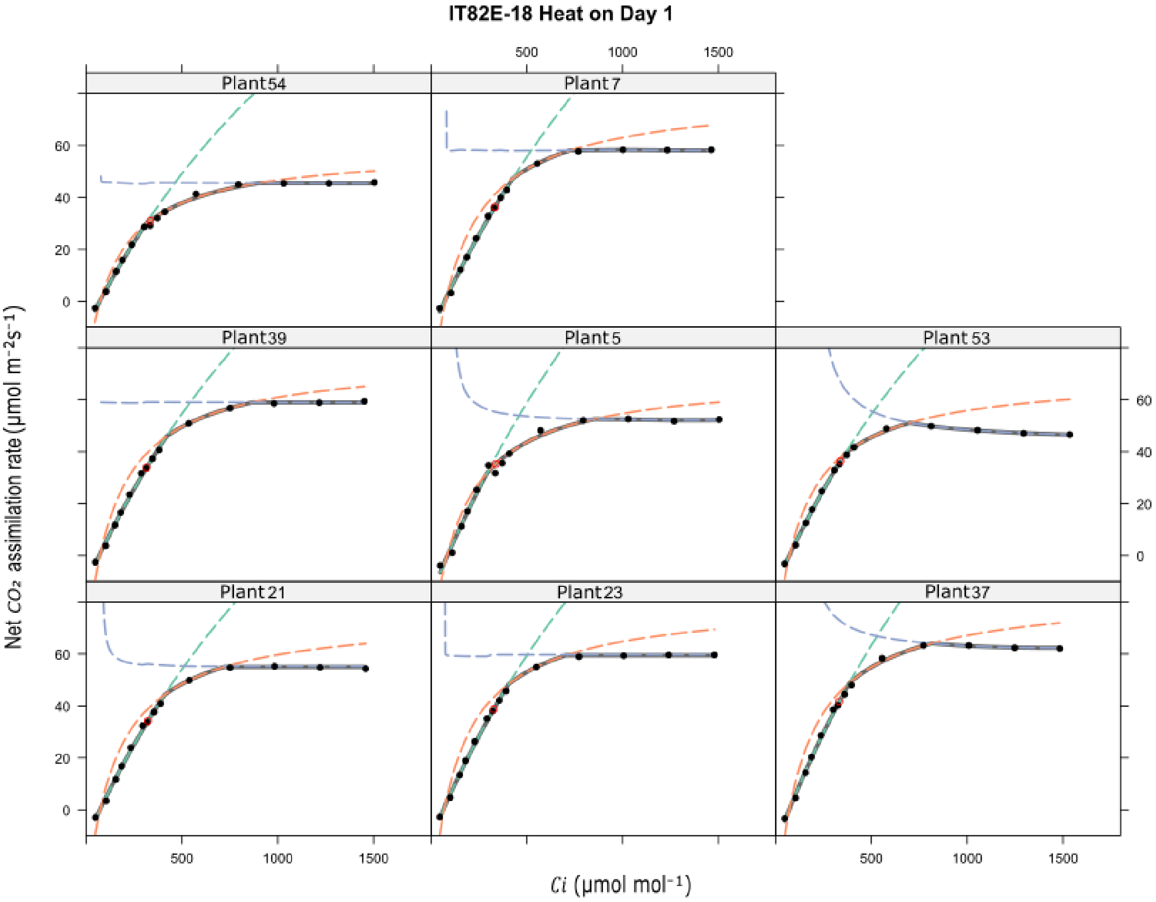

IT82E-18 Heat on Day 1
500
1000
1500
Plant 54
Plant 7
Plant 39
Plant 5
Plant 53
Plant 21
Plant 23
Plant 37
Net $CO_2$ assimilation rate (µmol $m^{-2}s^{-1}$)
60
40
20
0
60
40
20
0
60
40
20
0
500
1000
1500
500
1000
1500
$Ci$ (µmol $mol^{-1}$)

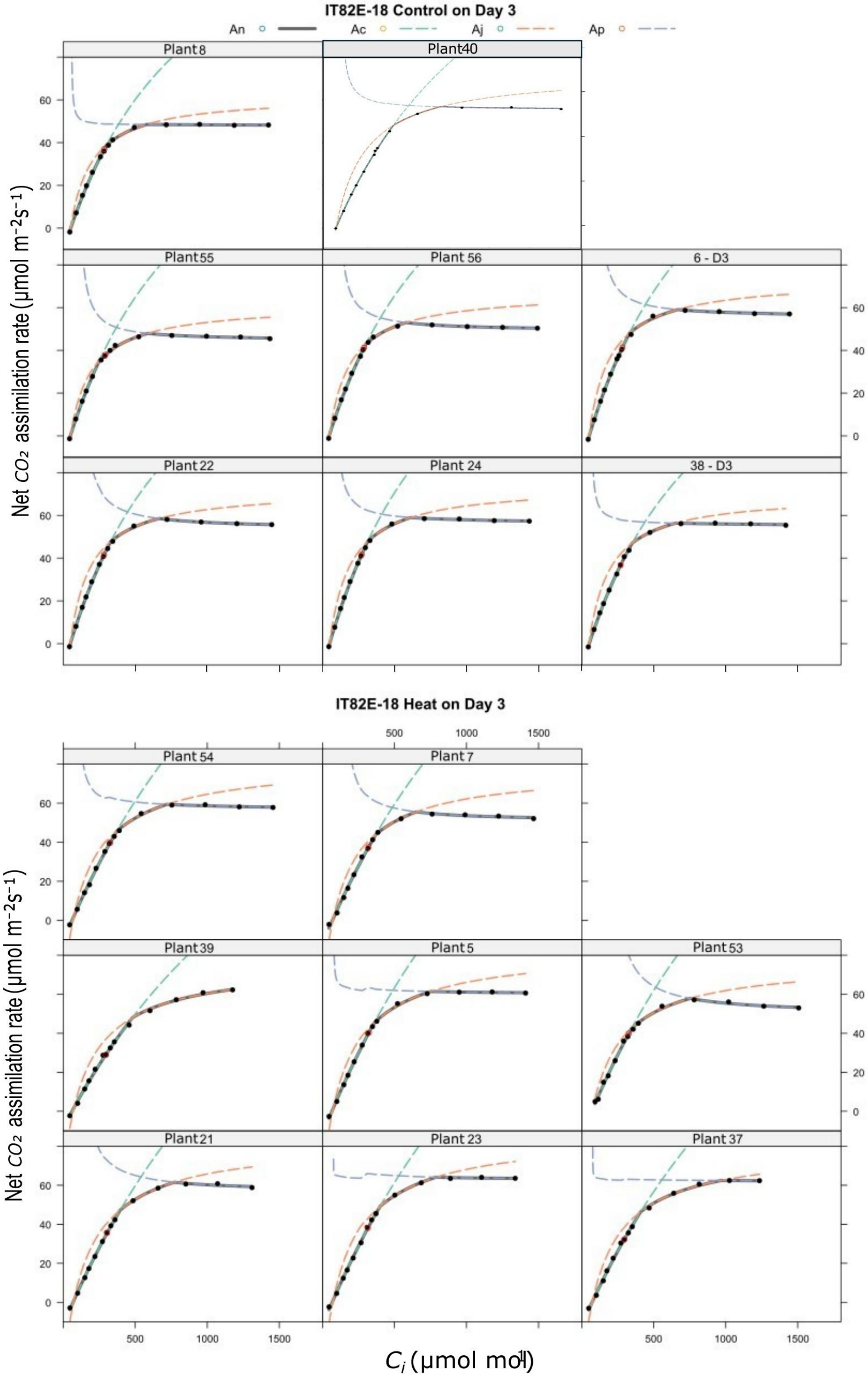

IT82E-18 Control on Day 3
An
Ac
Aj
Ap
Plant 8
Plant 40
Plant 55
Plant 56
6 - D3
Plant 22
Plant 24
38 - D3
60
40
20
0
60
40
20
0
60
40
20
0
Net $CO_2$ assimilation rate (μmol $m^{-2}s^{-1}$)
IT82E-18 Heat on Day 3
500
1000
1500
Plant 54
Plant 7
Plant 39
Plant 5
Plant 53
Plant 21
Plant 23
Plant 37
60
40
20
0
60
40
20
0
60
40
20
0
500
1000
1500
500
1000
1500
Net $CO_2$ assimilation rate (μmol $m^{-2}s^{-1}$)
$C_i$ (μmol $mol^{1}$)

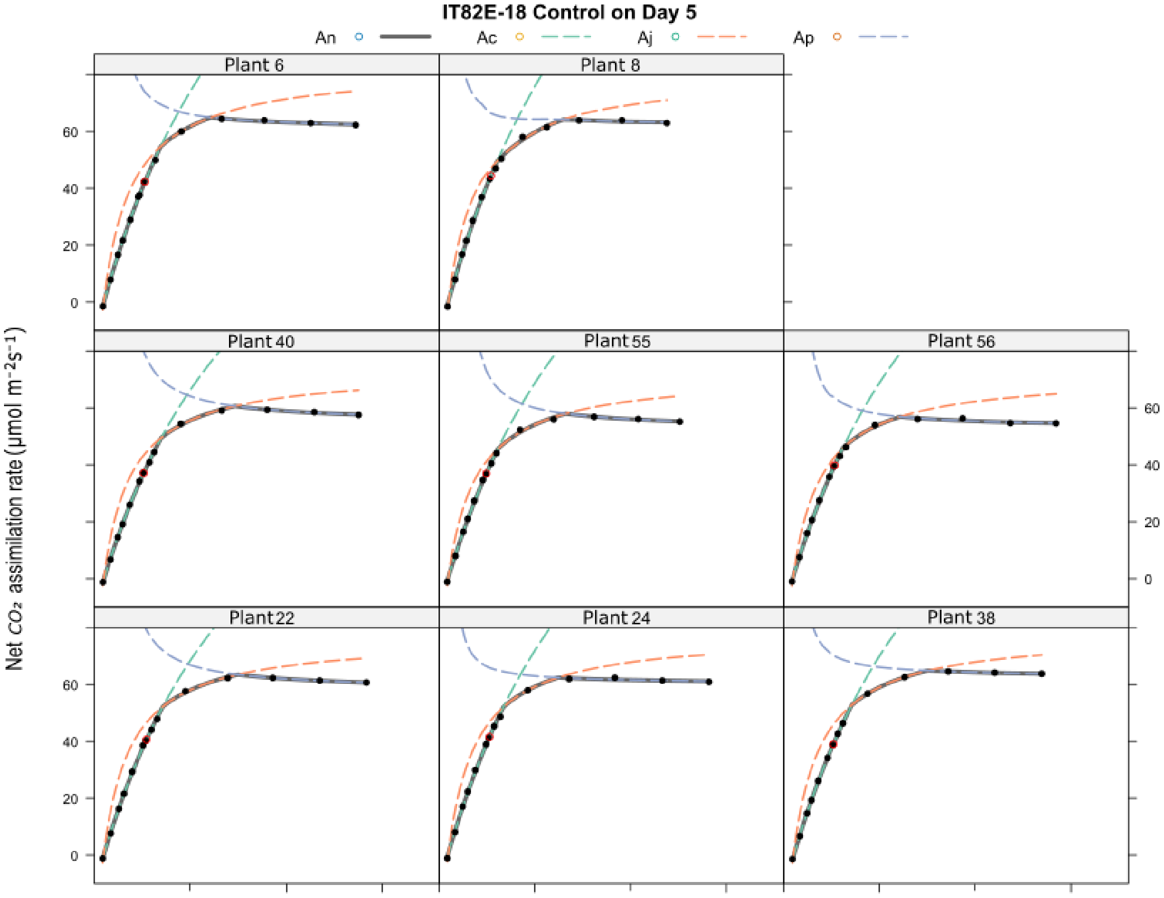


IT82E-18 Control on Day 5
An
Ac
Aj
Ap
Plant 6
Plant 8
Plant 40
Plant 55
Plant 56
Plant 22
Plant 24
Plant 38
Net $CO_2$ assimilation rate (µmol $m^{-2}s^{-1}$)
60
40
20
0
60
40
20
0
60
40
20
0


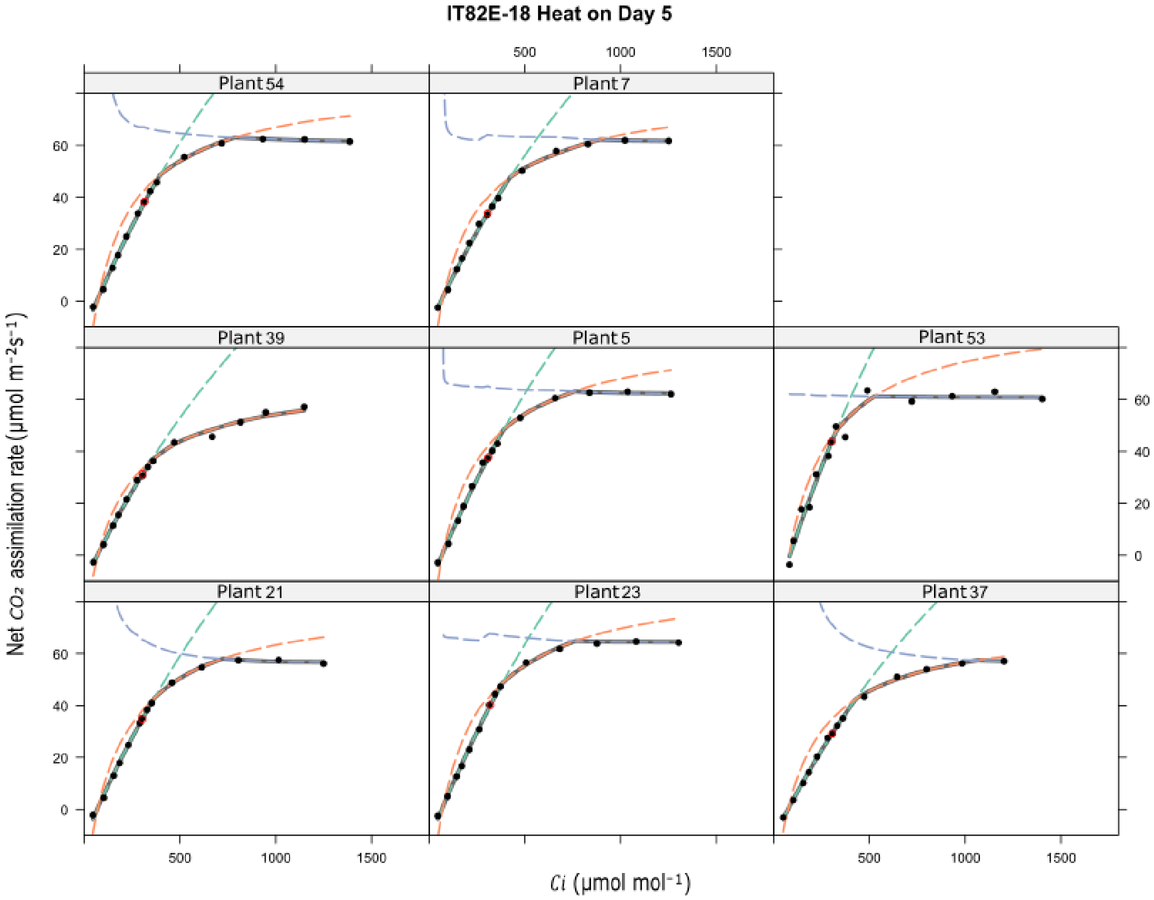


IT82E-18 Heat on Day 5
500
1000
1500
Plant 54
Plant 7
Plant 39
Plant 5
Plant 53
Plant 21
Plant 23
Plant 37
Net $CO_2$ assimilation rate (µmol $m^{-2}s^{-1}$)
60
40
20
0
60
40
20
0
60
40
20
0
500
1000
1500
500
1000
1500
$Ci$ (µmol $mol^{-1}$)

**IT82E-18 Control at Recovery**

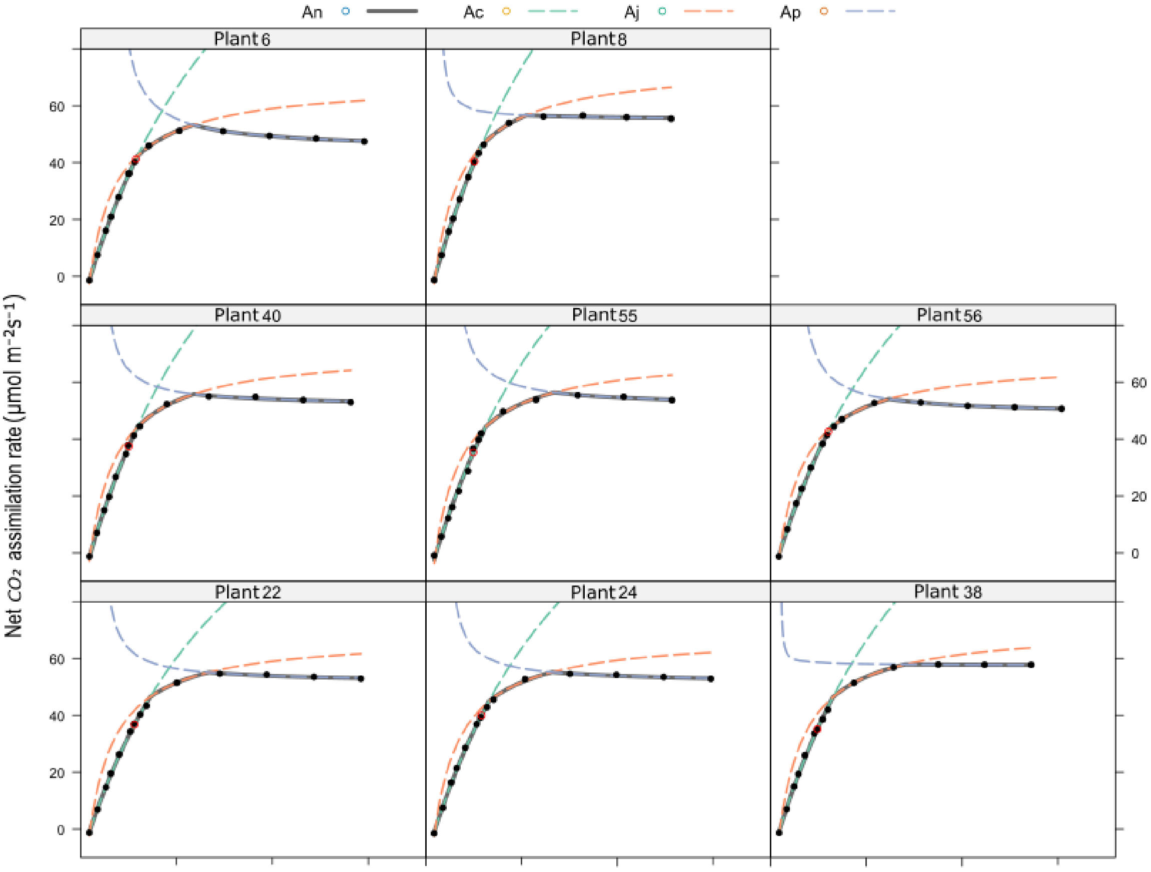


**IT82E-18 Heat at Recovery**

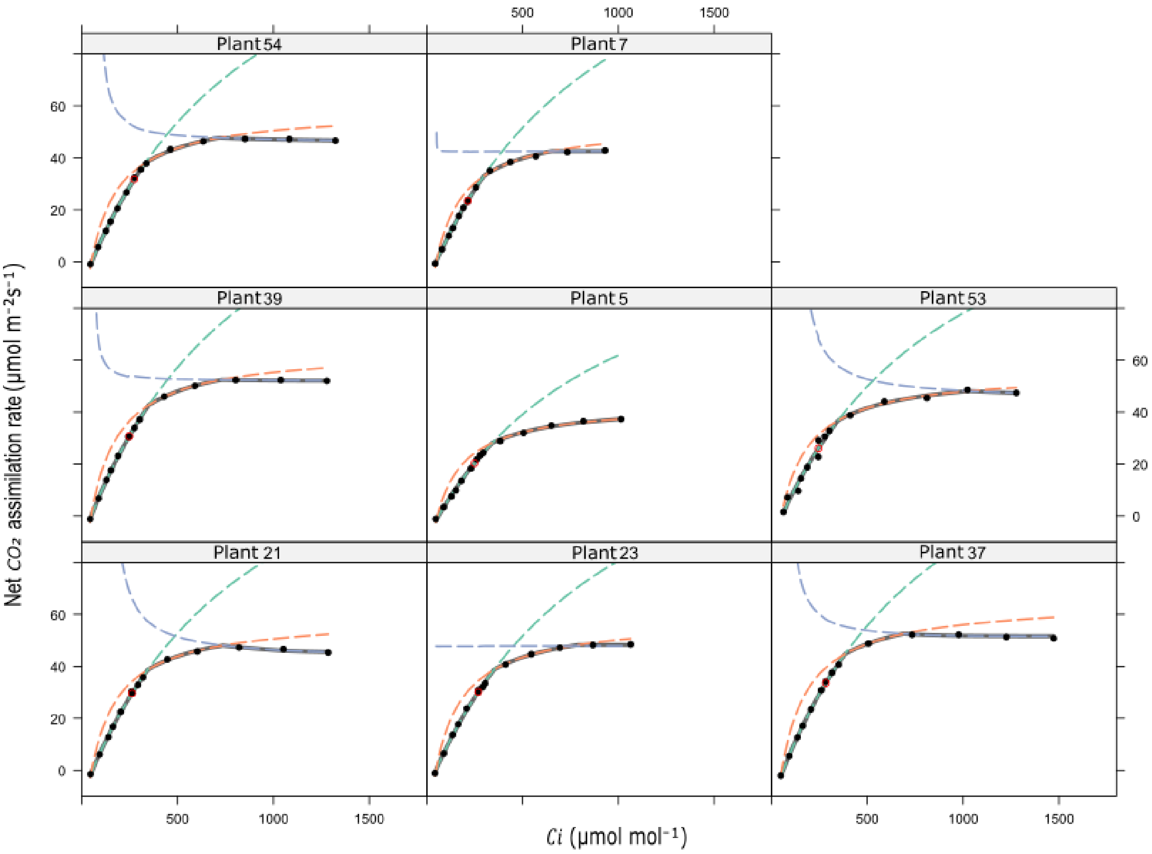

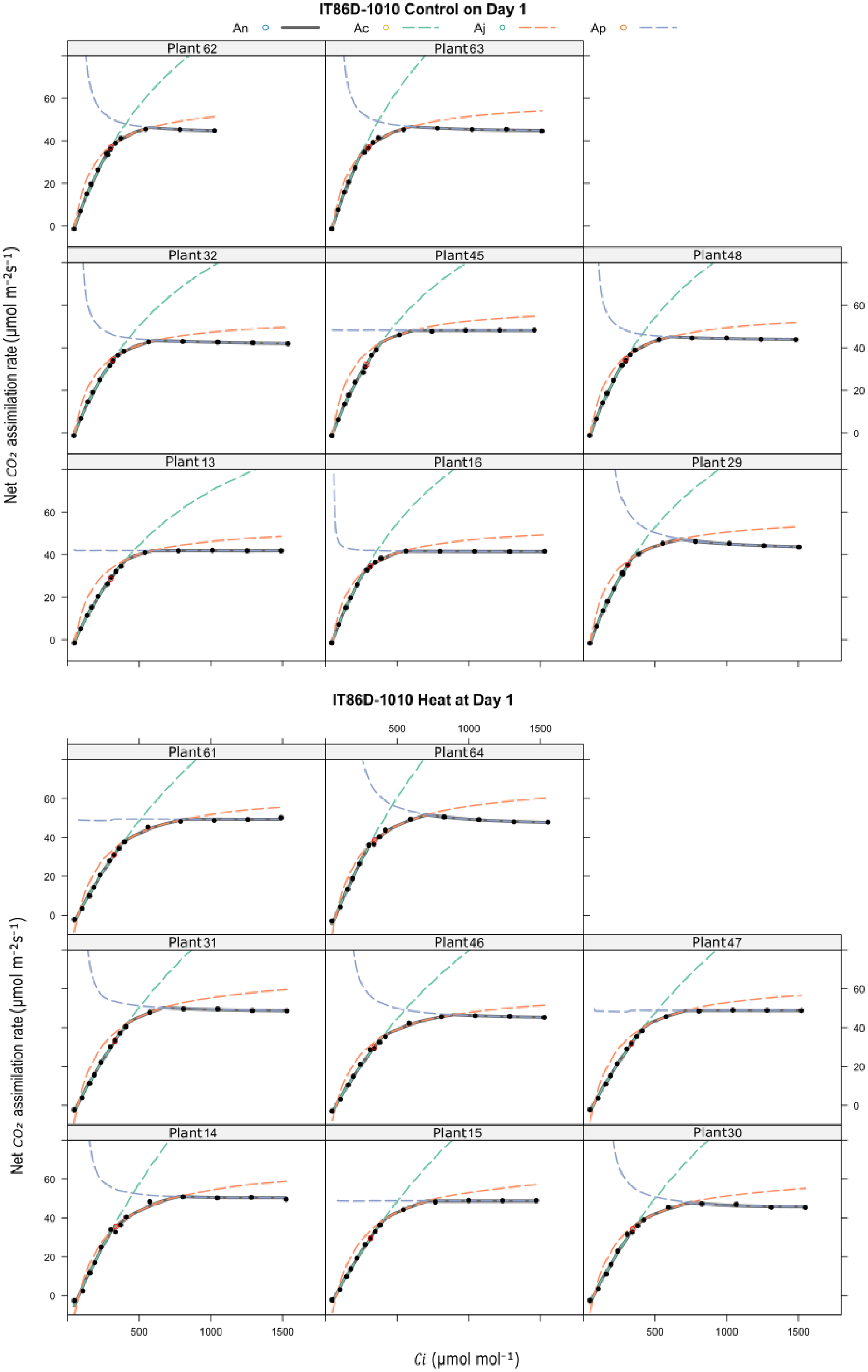

IT86D-1010 Control on Day 1
An
Ac
Aj
Ap
Plant 62
Plant 63
Plant 32
Plant 45
Plant 48
Plant 13
Plant 16
Plant 29
Net $CO_2$ assimilation rate (μmol $m^{-2}s^{-1}$)
0 20 40 60
IT86D-1010 Heat at Day 1
Plant 61
Plant 64
Plant 31
Plant 46
Plant 47
Plant 14
Plant 15
Plant 30
Net $CO_2$ assimilation rate (μmol $m^{-2}s^{-1}$)
0 20 40 60
500 1000 1500
$Ci$ (μmol $mol^{-1}$)

**IT86D-1010 Control on Day 3**

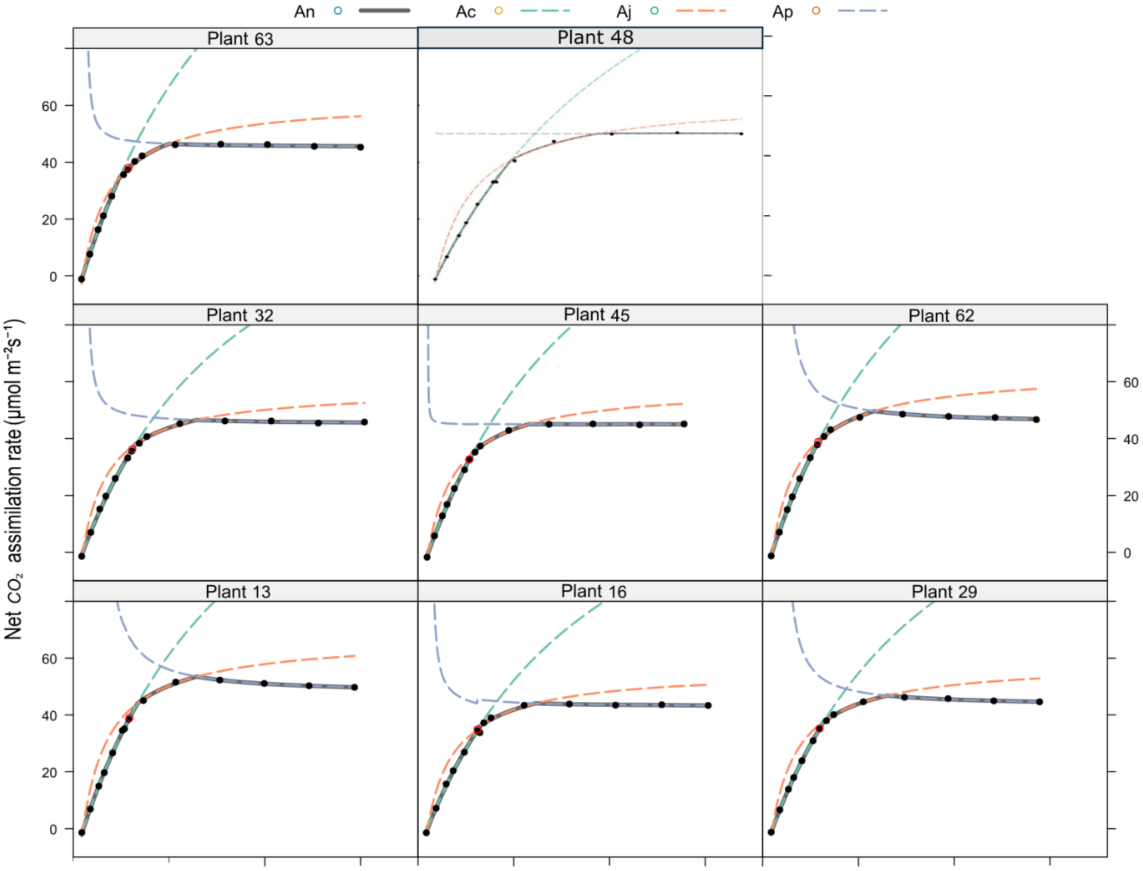


**IT86D-1010 Heat at Day 3**

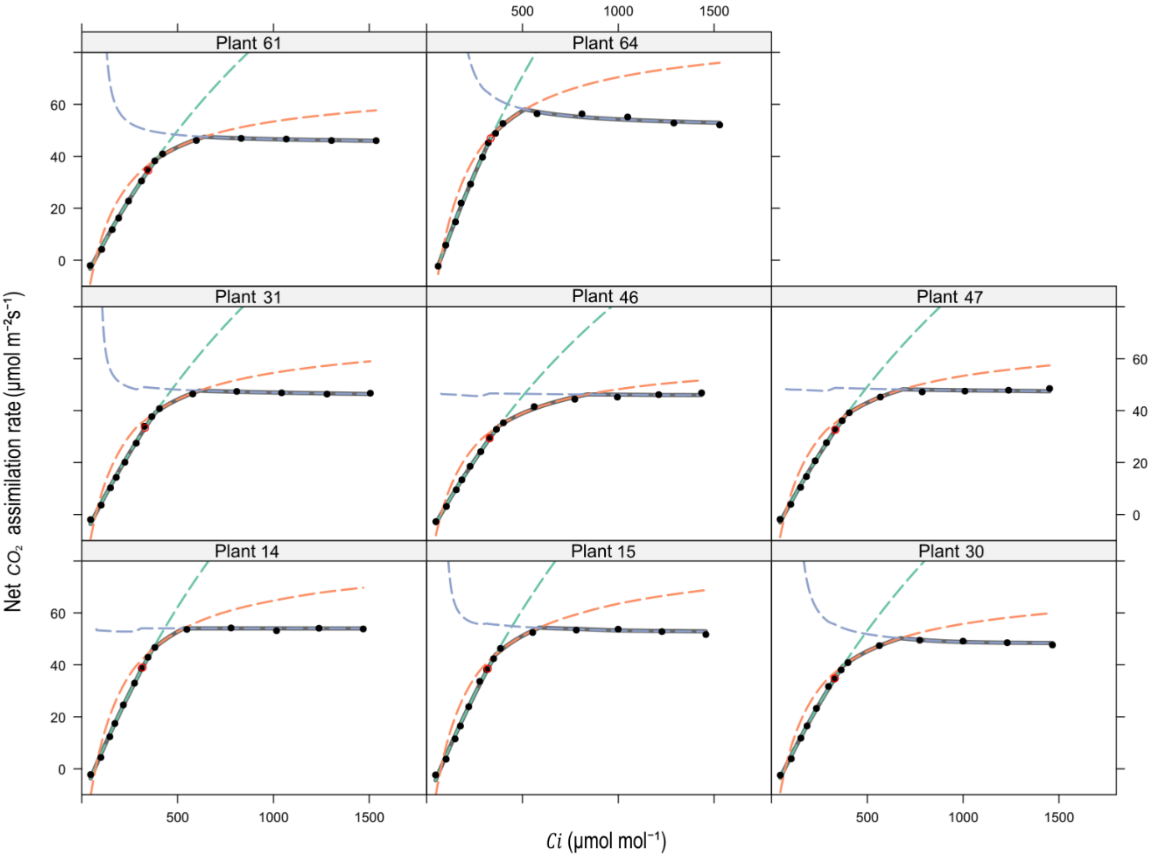

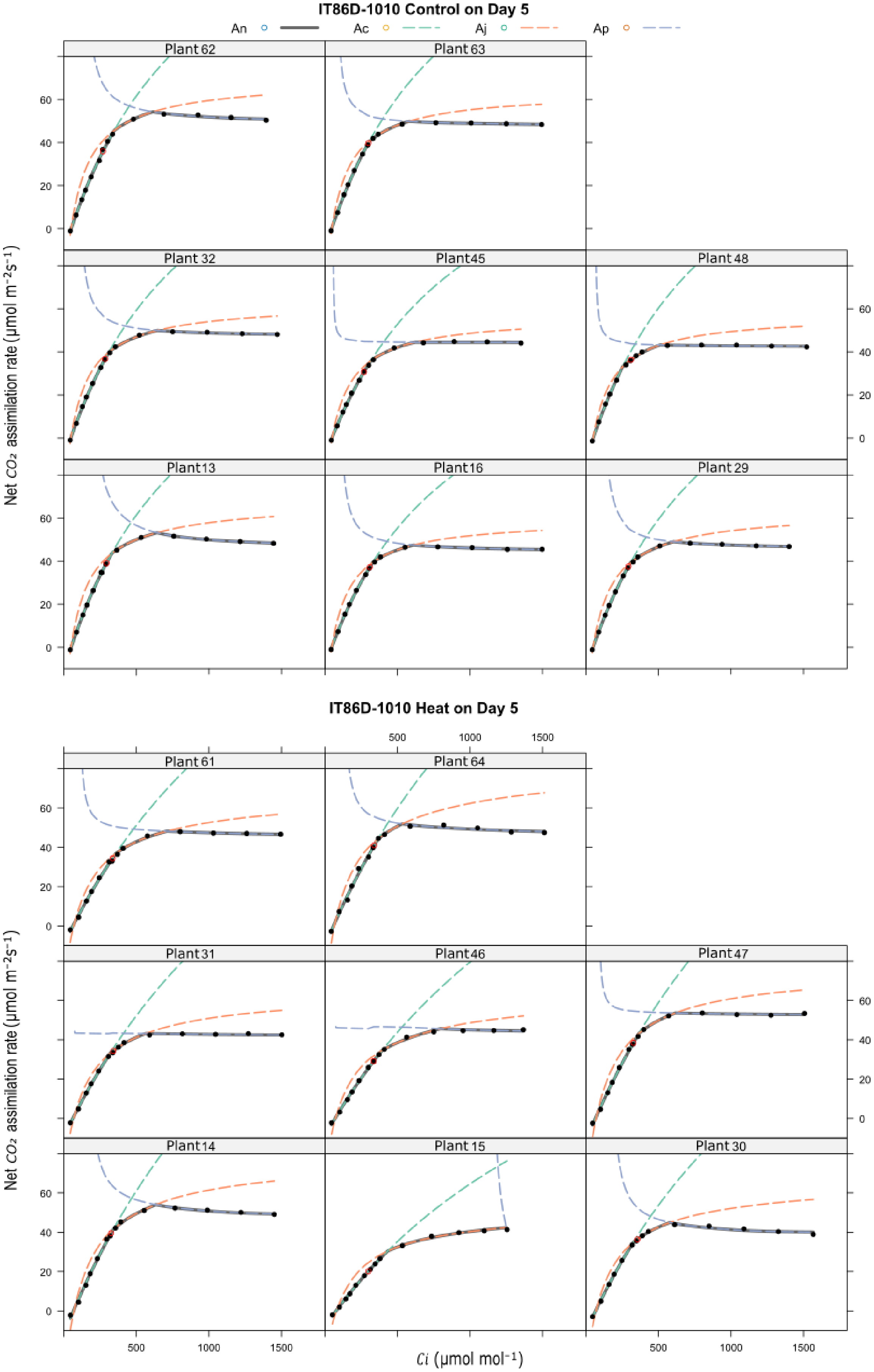

IT86D-1010 Control on Day 5
An
Ac
Aj
Ap
Plant 62
Plant 63
Plant 32
Plant 45
Plant 48
Plant 13
Plant 16
Plant 29
Net $CO_2$ assimilation rate (µmol $m^{-2}s^{-1}$)
0
20
40
60
IT86D-1010 Heat on Day 5
Plant 61
Plant 64
Plant 31
Plant 46
Plant 47
Plant 14
Plant 15
Plant 30
Net $CO_2$ assimilation rate (µmol $m^{-2}s^{-1}$)
0
20
40
60
500
1000
1500
$Ci$ (µmol $mol^{-1}$)

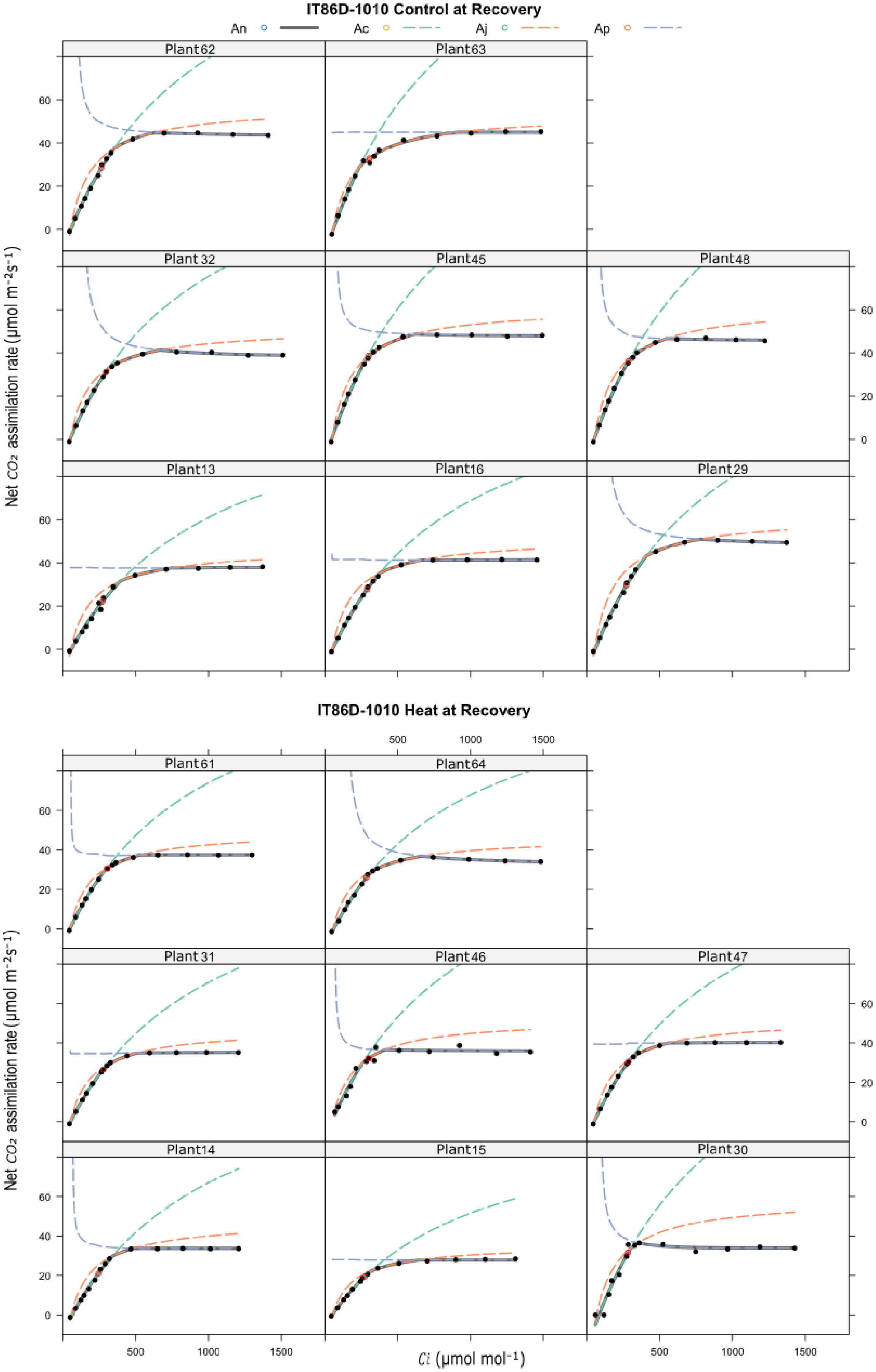

IT86D-1010 Control at Recovery
An
Ac
Aj
Ap
Plant 62
Plant 63
Plant 32
Plant 45
Plant 48
Plant 13
Plant 16
Plant 29
Net $CO_2$ assimilation rate ($\mu mol\ m^{-2}s^{-1}$)
0 20 40 60
IT86D-1010 Heat at Recovery
500 1000 1500
Plant 61
Plant 64
Plant 31
Plant 46
Plant 47
Plant 14
Plant 15
Plant 30
Net $CO_2$ assimilation rate ($\mu mol\ m^{-2}s^{-1}$)
0 20 40 60
500 1000 1500
$Ci$ ($\mu mol\ mol^{-1}$)

**Figure S5.** $A/C_i$ curve fitting of all treated plants (control and heat treated) for CB27, Yacine, IT82E-18 and IT86D-1010 on the (A) first day of the heatwave, (B) third day of the heatwave, (C) fifth day of the heatwave, and (D) third recovery day after the heatwave. Filed black circles: measured data used for fits, open black circles: measured data excluded from fits, open red circles: estimated operating point.

### Data availability

Raw data files and analysis have been submitted to Zenodo repository: 10.5281/zenodo.19110914
